# Vectorised tree search for evolutionary inference of millions of sequences

**DOI:** 10.64898/2026.12.14.773891

**Authors:** Samir Bhatt, Neil Scheidwasser, Matthew J. Penn, Frederik M. Andersen, Neil M. Ferguson, Christl A. Donnelly, Moritz U. G. Kraemer, Marc A. Suchard, Frank M. Aarestrup, Harrison B. H. Zhu, Mark P. Khurana, David A. Duchêne

## Abstract

Phylogenetic trees are central to understanding evolutionary processes in biological datasets. However, tree inference is usually performed by rearranging branches one at a time [1, 2], which is slow for large-scale datasets and prohibitive for measuring confidence with Felsenstein’s bootstrap [3, 4]. Here we present VecME, an optimisation framework for balanced minimum evolution [5] that encodes phylogenies as vectors of integers [6] so that many rearrangements are scored in parallel on graphics processing units (GPUs). Searching from local to whole-tree scales, VecME never stores the full distance matrix and remains statistically consistent for nearly tree-like data. On simulated data [7], VecME matches the accuracy of state-of-the-art minimum-evolution programs up to four orders of magnitude faster, inferring trees of ten million sequences in under an hour on one GPU. For two million SARS-CoV-2 genomes [8], the tree took 6 minutes on eight GPUs, and bootstrapping showed that a typical genome sat within small supported clades in most months, but not during the Omicron wave. On 4.2 million small-subunit ribosomal RNA sequences [9], VecME recovered the three domains of life without taxonomic constraints, although this single gene left most relationships among closely related sequences unresolved. Vector encodings of trees therefore make routine inference and its uncertainty possible at the scale of genomic databases.

---

Phylogenetics underpins much of modern biology and public health, from charting microbial diversity to tracking pathogens during epidemics. With sequencing costs falling faster than Moore’s law over the past decades [10, 11], datasets containing millions of evolutionary units have become increasingly common, from reference databases of marker genes [9] to genomic surveillance of pathogens [12, 13], while biodiversity consortia aim to sequence the genomes across entire groups of eukaryotes [14–16].

Inferring trees from big data and measuring their uncertainty remains highly computationally demanding due to the factorial rate at which tree space grows [17]. Well-established phylogenetic methods often rely on heuristic searches that apply tree rearrangements sequentially (e.g., via subtree pruning and regrafting, SPR; [1, 2]) and assess uncertainty with Felsenstein’s bootstrap, which repeats the search on resampled alignments [3]. To analyse millions of samples, recent methods typically focus on placing new data onto an existing tree [18] or grafting smaller inferences together using divide-and-conquer strategies [19, 20]. Alternatively, data compression formats have garnered interest in genomic surveillance to leverage high sequence similarity, for example by storing each genome as its differences from a reference [21, 22]. Nevertheless, bootstrapping is regarded as out of reach for large datasets, motivating alternative measures of support [4].

Distance-based inference methods naturally lend themselves to large-scale settings, as they require pairwise comparisons between samples which can be easily parallelised [20]. Among distance-based methods, balanced minimum evolution (BME) is widely recognised for being statistically consistent [23], with neighbour joining being a greedy heuristic algorithm under the BME criterion [24]. The method applies Occam’s razor to distances, preferring the tree that explains the observed distances with the least total evolutionary change, that being the smallest sum of branch lengths [23, 25, 26]. While the BME criterion can be optimised greedily using neighbour joining [24], searching it with tree rearrangements is markedly more accurate, especially on large trees [5, 27]. Under BME, all SPR moves of a tree can be scored in quadratic time [1], rather than the naive quartic time of rescoring each resulting tree from the distance matrix [5]. However, existing BME searches apply these moves one at a time [27] and store all pairwise distances, whose number grows quadratically with the number of sequences. Comparing the average sequences of subtrees avoids this storage, but is accurate only when distances are short or similar [28, 29].

Another avenue towards highly efficient phylogenetic inference lies in methods of data compressibility. Compressed vector-based encodings of binary trees [6, 30, 31] bring two major theoretical and practical benefits: they encode a phylogenetic tree without redundancy (bijectively), and they cast phylogenetics as a problem of vector inference that is amenable to highly efficient array operations [6]. However, tree searches built on such encodings [32, 33] have remained small or preliminary and thus not yet been leveraged in large-scale settings.

Here, we propose VecME, a framework for phylogenetic inference that expresses BME tree search as array operations suitable for massively parallel computation (Fig. 1). VecME leverages Phylo2Vec, a representation of binary trees of *N* sequences as a vector of *N* − 1 integers [6], in which changing a single element prunes one subtree and regrafts it elsewhere. All such changes are scored exactly and at once, using highly efficient calculation of the new tree length [1, 5], so that each step of the search becomes a few large, parallelisable array operations that make the most of state-of-the-art graphics processing units (GPUs). To scale to very large datasets, VecME repeats this search on windows of subtrees, from local to whole-tree scales, with a few weighted sequences standing for each subtree. VecME finds trees as short and as accurate as those of FastME [27], infers trees of ten million sequences in under an hour on one GPU, and makes Felsenstein’s bootstrap routine at this scale. We use it to infer phylogenies with bootstrap supports for millions of SARS-CoV-2 genomes and small-subunit rRNA sequences of the SILVA database, demonstrating the unique gains from vector-based GPU phylogenetic inference.

**Fig. 1.**
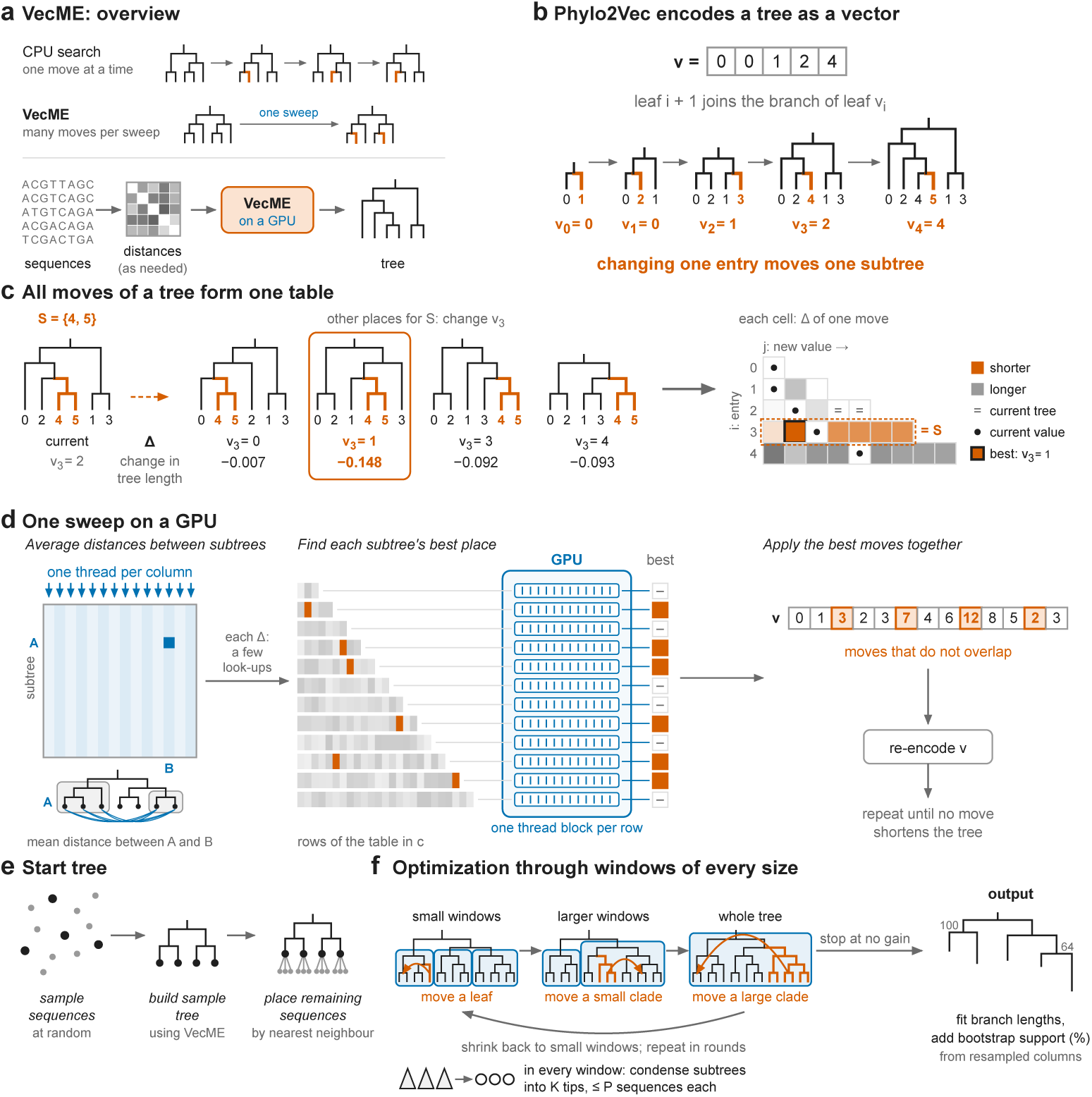
Overview of VecME. (**a**) VecME takes aligned sequences and returns a tree, applying many tree rearrangements in parallel using GPUs. (**b**) VecME relies on Phylo2Vec [6], which writes a tree of *N* leaves as a vector of *N −* 1 integers. Changing one entry moves one subtree. (**c**) Changing *v*_3_ moves the subtree *S* = *{*4, 5*}* and changes the tree length, the sum of the branch lengths fitted by balanced minimum evolution, by Δ; the best value, *v*_3_ = 1, is kept. Changing every entry gives a table of all moves. (**d**) One sweep on a GPU: mean distances between subtrees, one thread per column; the best place of each subtree, one thread block per row; then the best moves that do not overlap, applied together. (**e**) Tree initialization. A tree of a random sample of the sequences, built by VecME, with every other sequence placed next to its nearest neighbour in the sample. (**f**) Optimization scheme. Each window condenses up to *K* subtrees into leaves represented by at most *P* sequences each. Window sizes grow to the whole tree and shrink back, in rounds, until a round no longer shortens the tree. VecME then fits branch lengths and, optionally, bootstrap support from resampled alignment columns.

## Results

### Minimum-evolution tree search on GPUs

VecME takes aligned sequences and searches for the tree of minimum length under BME, computing distances on the GPU as they are needed (Fig. 1a). Existing BME searches take the tree as nodes linked by pointers and apply one SPR move at a time, each waiting for the last [27]. Instead, VecME takes the tree as an ordered Phylo2Vec vector *v* of *N* − 1 integers [6, 32], in which leaf *i* + 1 joins the branch of leaf *v_i_*, so that changing one entry prunes one subtree and regrafts it elsewhere (Fig. 1b). Starting from this representation, we take every valid change of a single coordinate of the vector, *v_i_* → *j* with 0 ≤ *j* ≤ 2*i*, which includes attachments to internal branches (Fig. 1c). For each of the resulting (*N* – 1)^2^ possible changes, we then calculate the difference in tree length from the starting tree, and these values form a table of all such moves (or a discrete gradient), which we denote as the matrix Δ. Each difference can be calculated from a balanced-distances matrix *A*, which holds the average distance between every pair of subtrees in the starting tree, with the weight of each sequence halved at every branching [1, 5] (Methods). Re-evaluating the tree length of each of these trees would scale quartically (*O*(*N*^4^)) with the number of sequences, while our approach scales quadratically (*O*(*N*^2^)) for the table of all moves (Supplementary Proposition S1.1).

The distance scores from a given tree evaluate the BME objective without approximation. In VecME, a vast sweep across trees is done for a single starting tree, with all values computed independently, so that the whole gradient is computed in parallel on the GPU (Fig. 1d). The best move of each subtree is kept, and the best moves that do not overlap are applied together before the next sweep. Our approach sweeps across elements of the vector such that a vast range of changes are examined, including around 50% of the possible SPR moves in one sweep that moves only one of the two subtrees at each branching, and over 90% after a second sweep with the leaves numbered in reverse, which moves the alternative subtree (Supplementary Section S3). To scale to very large trees, each search can be reduced to a window of the tree rather than calculating the full *A* matrix, whose size grows with the square of the number of sequences. A window contains at most *K* subtrees, which are treated as leaves, and the relationships among these subtrees are refined with the rest of the tree as one additional subtree (Fig. 1f). As for *A*, balanced distances between subtrees are calculated. When these are exact, moves among the subtrees of a window change the tree length exactly as they would on the full tree, by the established BME condensation identity [34].

We make subtree-distance calculation tractable by letting at most *P* weighted sequences stand for each subtree when distances are averaged, and we call them its representatives. Every sequence remains in the tree. These averages are exact for subtrees of at most *P* sequences, and their error is bounded for larger subtrees (Methods). When distances are close to tree-like and the subtrees are clades of the true tree, improving moves within a window are guaranteed to lead to the true arrangement of the subtrees, with or without the cap of *P* sequences (Supplementary Proposition S3.4), and we found accuracy to be kept when the cap was varied from 16 to 256 sequences, with topological error changing by at most 0.03 percentage points (Supplementary Table S1).

Each window thus needs at most *K*^2^*P*^2^ distances between pairs of sequences, however many sequences the tree holds, and no full distance matrix is ever formed. The search starts from a tree of a random sample of the sequences, itself inferred by VecME, to which every other sequence is added next to its nearest neighbour in the sample (Fig. 1e). The windows are then selected across multiple phylogenetic depths using a *multi-scale V-cycle*, as in multigrid solvers [35] (Supplementary Algorithm S3): local windows are followed by progressively broader rearrangements, reaching the backbone of the whole tree before returning to finer scales. Subtrees are rebuilt from the updated tree between passes, allowing subsequent searches to reconsider connections held fixed in earlier windows. The resulting search combines local refinement with changes spanning the whole tree. Branch lengths of the final tree are then estimated from representatives of each subtree, in work that is linear in the number of sequences. Windows that do not overlap are searched at the same time, on one or several GPUs, and for a given seed the search returns the same tree on any number of GPUs (Methods).

### Accurate trees of ten million sequences

We used the RNASim alignments of the PASTA benchmark [7], simulated under a biophysical model of RNA evolution that our Jukes–Cantor (JC) distances do not match, and JC alignments that we simulated on the same trees. On these alignments of one thousand to ten million sequences (Fig. 2a), VecME ran 7 to 440 times faster than CPU methods and 1.4 to 14 times faster than DIPPER [20] on the same GPU. Ten million sequences took 48 min (JC) and 18 min (RNASim) on one GPU, with up to 70 and 20 GiB of GPU memory and 152 and 25 GiB of host memory in use (Supplementary Table S4; Supplementary Figs. S1 and S2). Its normalised RF distance was lower than DIPPER’s at every size and about half of DIPPER’s or less from 50,000 sequences upwards. At 100,000 RNASim sequences its accuracy equalled that of FastTree’s minimum-evolution search (8.75% RF distance for both), whereas maximum-likelihood refinement was more accurate (6.98%) but took 80 to 160 times as long as VecME (Supplementary Table S7).

**Fig. 2.**
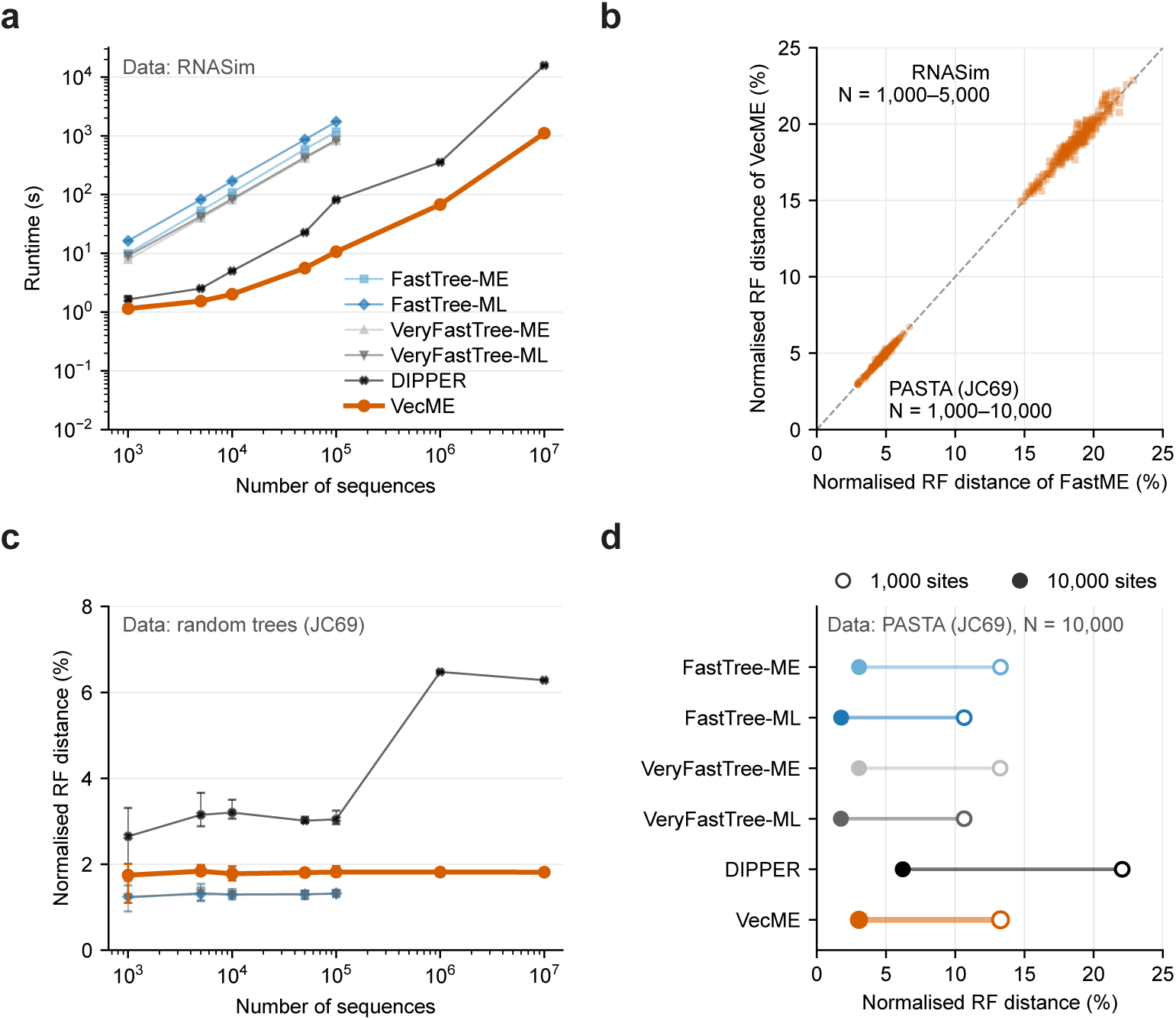
VecME scales to ten million sequences without losing accuracy. (**a**) Runtime on RNASim alignments. FastTree and VeryFastTree ran with (ML) or without (ME) their maximum-likelihood phase. (**b**) Normalised Robinson–Foulds (RF) distance to the true tree of VecME against that of FastME, both given the same distances, on 475 alignments. (**c**) Normalised RF distance on Jukes–Cantor (JC69) alignments simulated on random trees; symbols as in **a**. (**d**) Normalised RF distance at 10^4^ sequences on JC69 alignments of 1,000 (open) and 10,000 sites (filled) simulated on the PASTA tree [7]. In **a**, **c** and **d**, points give the mean over replicates (Methods) and whiskers their range.

We then tested whether VecME finds trees as good as FastME [27], the state-of-the-art minimum-evolution program, which operates over the full tree and distance matrix. On 475 JC and RNASim alignments of 1,000–10,000 and 1,000–5,000 sequences, respectively, each program starting from its own initial tree, VecME trees differed from FastME’s in BME length by 1.6 parts per million (ppm) on average, with a mean absolute difference of 5 ppm, and were equally close to the true tree, with normalized RF distance differing by 0.08 percentage points (Fig. 2b; Supplementary Table S3). Neither program’s trees were uniformly shorter, and the two programs reached trees of equal length when started from the same random tree. Started from a random tree at 10,000 sequences, VecME was as accurate as from its own starting tree, whereas FastTree and VeryFastTree without their maximum-likelihood phase were not (Supplementary Table S8). A sweep examines only part of the SPR neighbourhood of a tree, yet an exhaustive SPR search shortened VecME trees by under 1 ppm on average (Supplementary Section S3). At 10,000 JC sequences, FastME took 4.5 h on one CPU thread and VecME 1.1 s on one GPU.

The JC and RNASim alignments of a million and ten million sequences were built by expanding each sequence of a 100,000-sequence alignment into a clade of closely related sequences (Methods), preserving the deep branches of the original tree while adding shallow structure. On those inherited branches, error changed little despite the 100-fold increase in size: from 2.56% to 2.88% for JC and from 8.86% to 9.17% for RNASim. This shows that, in this setting, our method preserves accuracy in the deep structure of the tree, even when clades hold far more sequences than the representatives that stand for them.

On JC alignments simulated on random trees, in which no sequences were added by expansion, error was 1.7–1.8% at every size from one thousand to ten million sequences, and ten million took 44 min (Fig. 2c; Supplementary Table S10; Supplementary Fig. S3). On these alignments, up to the 100,000 sequences at which they were run, the minimum-evolution searches of FastTree and VeryFastTree reached the same error (1.8%) and their maximum-likelihood searches 1.2–1.3%. The error that remains is set by the data and the BME criterion rather than by the search (Fig. 2d): when JC alignments of 10,000 sequences were lengthened from 10^4^ to 10^6^ sites, error fell from 3.06% to 0.26%, and in every case the inferred tree was shorter under BME than the true tree, implying that even a perfect search under BME would not have returned the true tree (Supplementary Table S9).

Fast inference also enabled bootstrap assessment at million-sequence scale. For the one-million-sequence RNASim benchmark, 64 column-bootstrap replicates required 130 min on one GPU. On a random-tree simulation of one million sequences, exact bootstrap support (the share of bootstrap trees containing a split) from 64 replicates distinguished correct from incorrect splits with an area under the receiver operating characteristic curve (ROC AUC) of 0.98. Support reached at least 95% for 93% of splits, of which only 0.05% were incorrect, and this held for clades of up to 10,000 sequences, with none of the 152 well-supported larger clades incorrect. Eight repeated searches on the unchanged alignment yielded 99.96% split agreement, indicating high search reproducibility (Supplementary Section S5; Supplementary Table S6; Supplementary Fig. S4). These results show that bootstrapping is both computationally practical and informative about topological accuracy at a one-million-sequence scale.

### Phylogenetics at outbreak speed

On nine pandemic-scale simulations of 100,000–500,000 sequences from the previously published CMAPLE benchmark [22], VecME inferred trees nearly identical in accuracy to CMAPLE’s while running 14–65 times faster on a single GPU than CMAPLE on 12 CPU threads (Fig. 3a; Supplementary Table S5). Normalized RF distance was 0.04–0.62 percentage points above CMAPLE’s, and at most 0.3 points above it on true splits carrying at least one expected substitution. The remaining differences concern splits that the data cannot reliably resolve. In a bootstrapped 100,000-sequence simulation, 97% of our splits absent from the CMAPLE tree had near-zero estimated length, with mean bootstrap support of 37% against 89% for shared splits, and every split of our tree with an estimated length of two or more substitutions was shared. The CMAPLE tree and the true tree differed from the VecME tree at 11.8% and 12.1% of splits, less than the 64 bootstrap trees did on average (17.3%), and every branch to which CMAPLE assigned positive length was present in the VecME tree or in at least one bootstrap tree. Disagreement between methods therefore lies within the variation introduced by resampling the alignment, suggesting both an accurate tree reconstruction and robust estimation of uncertainty.

**Fig. 3.**
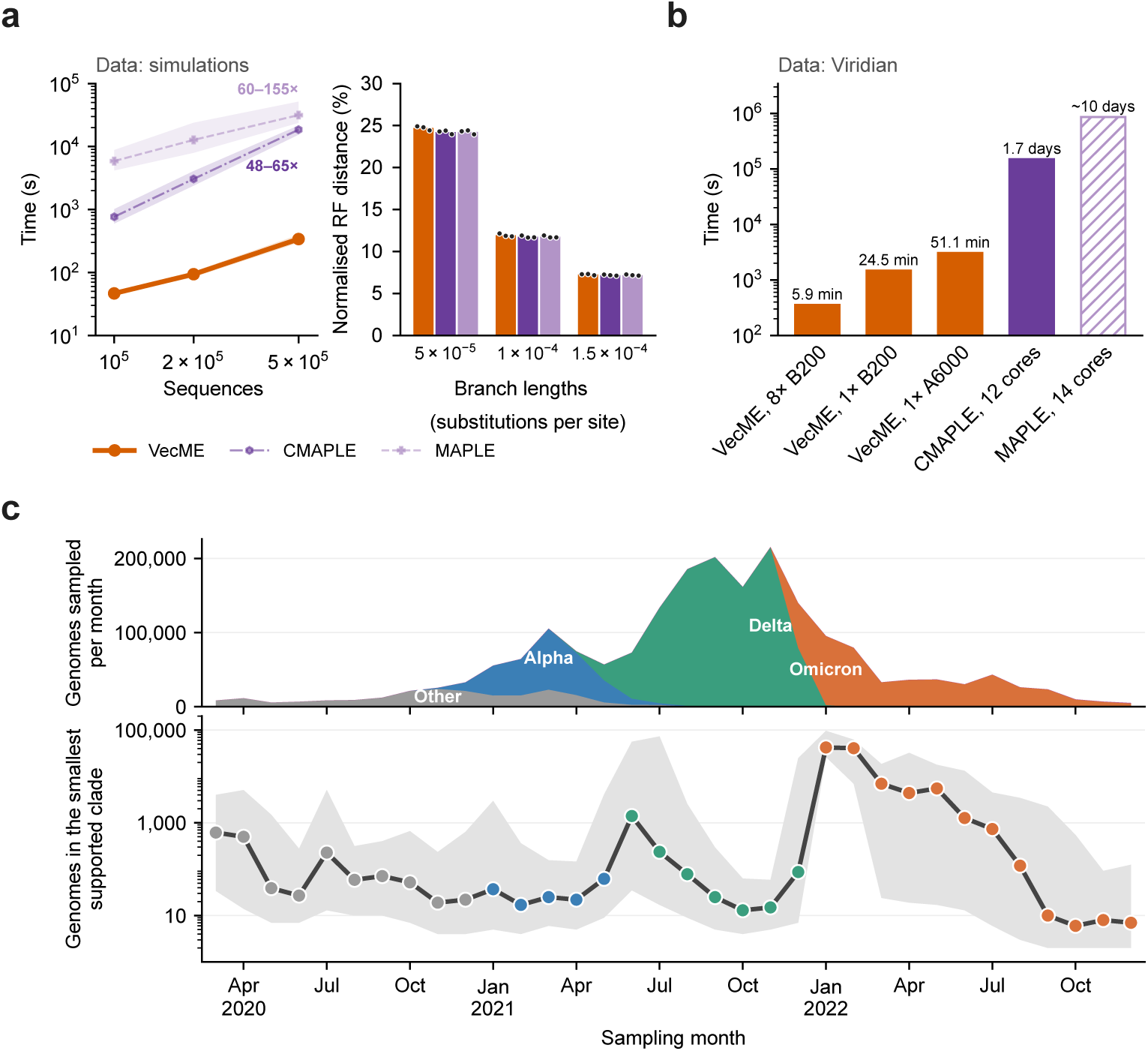
Pandemic-scale phylogenetics with VecME. (**a**) Simulated pandemics of the CMAPLE benchmark [22]: 10^5^, 2 × 10^5^ and 5 × 10^5^ sequences at three mean branch lengths, one run each; MAPLE times are from the benchmark’s archived runs. Left: time against the number of sequences; lines give the geometric mean over the three branch lengths, shading their range, and numbers how many times longer CMAPLE and MAPLE took than VecME at 5 × 10^5^ sequences. Right: normalised RF distance to the true tree; bars give the mean over the three sizes, dots each size (smallest to largest). (**b**) Time to a tree of 2,072,111 SARS-CoV-2 genomes from the Viridian dataset [8], by program and hardware; the hatched bar is the time reported for MAPLE [4]. (**c**) Top: genomes sampled per month, by variant. Bottom: for each genome, the number of genomes sampled within 15 days in the smallest clade around it with at least 70% transfer support and a branch of at least half a substitution; median by month (dots, coloured by the month’s most common variant) and interquartile range (shading).

We next analysed 2,072,111 SARS-CoV-2 genomes assembled by Viridian [8], inferring the tree in 24.5 min on one B200 GPU and 5.9 min on eight, and in 51.1 min on a single workstation GPU (versus 1.7 days for CMAPLE on 12 CPU threads and around 10 days on 14 CPU cores for the maximum-likelihood tree of these genomes [4]; Fig. 3b), and 100 bootstrap replicates in 42 GPU-hours. The tree shared 88% of its branches of at least half a substitution with the maximum-likelihood tree of these genomes (Supplementary Table S11). Alpha, Delta and Omicron formed strongly supported clades (Supplementary Table S12), but finer relationships were poorly resolved during lineage replacement. At 70% transfer support [36], the smallest supported clade around each genome contained a median of fewer than 100 genomes sampled within 15 days of it in most months, rising to about 42,000 during Omicron’s emergence (Fig. 3c; Supplementary Table S13). Routine bootstrap analysis at this scale could support the stratified identification and tracking of emerging lineages and help public health teams assess the reliability of inferred transmission clusters and introductions.

### Routine analysis of the Tree of Life

Finally, we inferred a bootstrapped phylogeny of SILVA Release 144 [9], 9,183,096 aligned small-subunit rRNA sequences, of which 4,212,929 distinct sequences with at least 1,200 valid sites entered the tree search, using a GTR + Γ distance fitted to the alignment (Methods; Supplementary Table S2). The tree took 28 min on one GPU, 5 min on eight, and 100 bootstrap replicates 45 GPU-hours total. Without taxonomic constraints, the tree recovered Bacteria, Archaea and Eukaryota with transfer bootstrap support of 100, 91 and 100% respectively (Fig. 4a). The reference tree thus shows the classical three domains, but Archaea formed a single group in 81 of the 100 bootstrap trees, and in all 19 others Eukaryota grouped with the Asgard and TACK archaea, the arrangement that better-fitting models of rRNA have favoured [37]. Support rose with clade size, from a median of 30% for pairs of sequences to 88% for clades of more than 10,000, and 77% of all branches had support below 70% (Fig. 4b; Supplementary Table S14). Large groups in this reference tree are therefore well supported, whereas most relationships among closely related sequences are not resolved by this short gene. Even so, nearly half a million branches had support of at least 90%, or roughly one for every nine sequences.

**Fig. 4.**
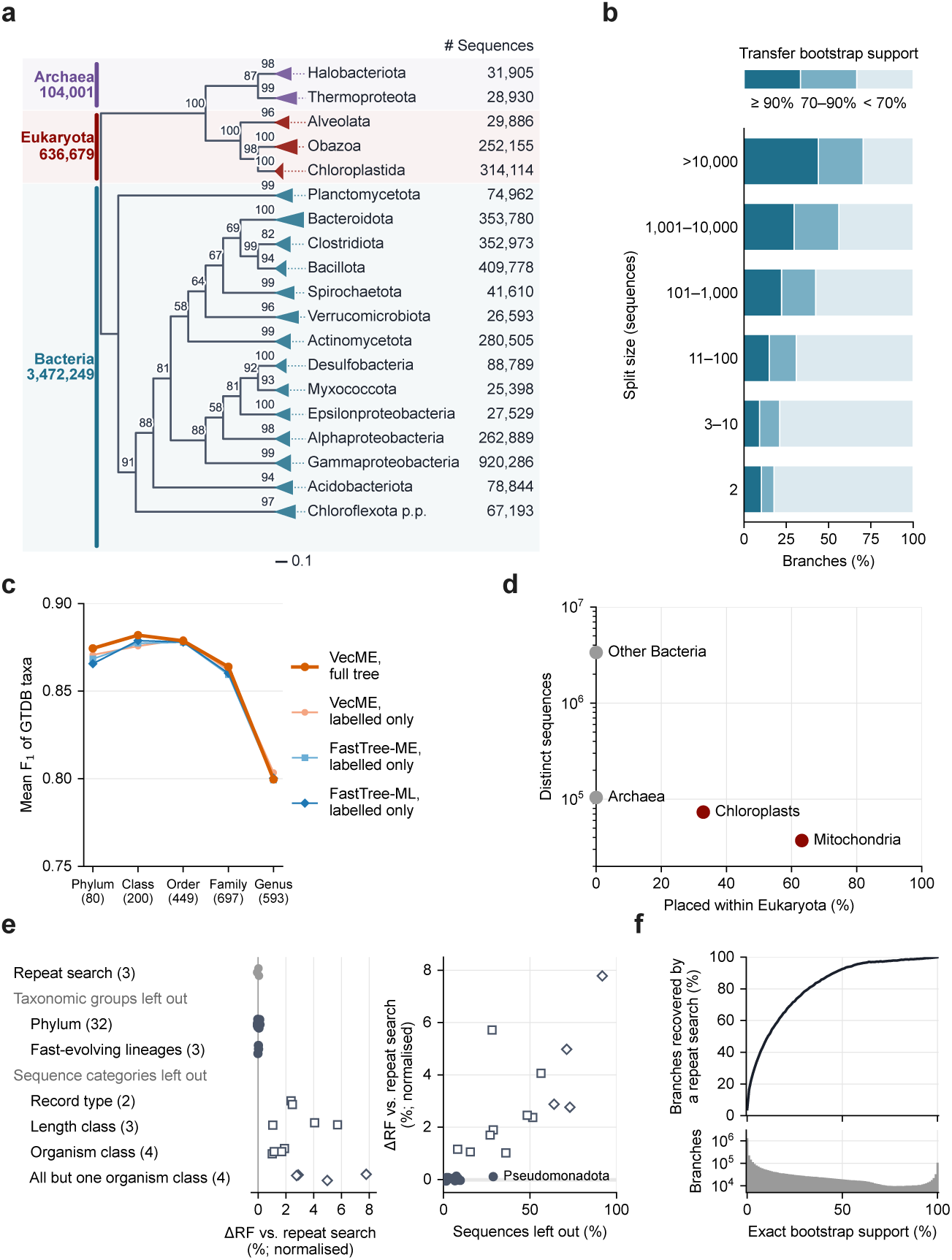
SILVA 144 phylogeny with bootstrap support. Tree of 9,183,096 small-subunit rRNA sequences (4,212,929 distinct sequences searched), with transfer bootstrap support [36] from 100 replicates. (**a**) The tree reduced to the three domains and 20 major clades, each at the branch that best matches its SILVA taxon, rooted between Bacteria and the clade of Archaea and Eukaryota; numbers give the support (%) of the branch ending there. A triangle’s length shows the clade’s median depth (scale bar, substitutions per site). (**b**) Support of the 4,212,926 internal branches by split size. (**c**) Mean F_1_ of the Genome Taxonomy Database (GTDB) taxa of the 19,777 sequences it classifies, by rank, in the full tree and in trees of these sequences alone; numbers of taxa in parentheses. (**d**) Share of each group of sequences, by SILVA label, placed within the Eukaryota clade, against the group’s number of distinct sequences. (**e**) Trees rebuilt without groups of sequences (runs in parentheses). ΔRF: how much more a rebuilt tree differs from the original tree than a repeat search does (normalised Robinson–Foulds distance on the remaining sequences); grey band, repeat searches. Left, by group; right, by share of sequences left out. (**f**) Branches of the tree recovered by a repeat search by exact bootstrap support; below, the branches with each support.

On the 19,777 sequences with genome-based classifications from the Genome Taxonomy Database [38], the full tree recovered genera, families and higher ranks as accurately as trees of those sequences alone, built by VecME or by maximum likelihood (mean F_1_ of 0.80 for genera in each case; Fig. 4c; Supplementary Table S15). Of the sequences labelled as chloroplast, 33% were placed within Eukaryota rather than Bacteria, as were 63% of those labelled as mitochondrial, against 22 of the 3.36 million other bacterial sequences (Fig. 4d), suggesting that trees at this scale can be used for annotation review.

Repeat searches from different random starts recovered 99.7% of the branches found in at least 90% of bootstrap trees but only 4% of those found in none, so support predicts which branches are reproducible (Fig. 4f). Because each tree takes minutes, groups of sequences can also be left out and the tree rebuilt (Fig. 4e). Removing any of the 32 largest phyla, even Pseudomonadota with 29% of the sequences, or the organelles and other fast-evolving lineages changed the tree no more than a repeat search did (normalised RF distance within 0.13 percentage points of the repeat searches’). Removing a category of sequences spread across the tree, by length, organism class or record type, increased it by 1.0–5.7 points, and keeping only one organism class by up to 7.8 points.

## Outlook

VecME makes phylogenetic inference with bootstrap assessment practical at the scale of modern molecular databases covering large portions of the Tree of Life [9, 16, 39–41]. Its speed comes from organising tree search around parallel array operations, combining the simultaneous evaluation of many rearrangements with searches across evolutionary scales that bound the memory required for each window. The unique fit of this method to GPU infrastructure raises the importance of hardware-guided methods, long recognised in machine learning [42], in the life sciences [20, 43]. Overall, our results show how designing the representation of a tree and the organisation of its search together can extend the reach of well-established statistical criteria.

At the speeds reported here, bootstrap resampling [3], repeated searches and tests of sensitivity to taxon sampling can become routine components of large-scale phylogenetic analysis. In SARS-CoV-2, understanding fine relationships was complicated due to poor support in the early outbreak and during lineage replacement [44–46], while in the small-subunit rRNA Tree of Life, many major groups are well supported but most relationships among closely related sequences remain unresolved by the short marker gene [47, 48]. Both examples show that dense sampling can coexist with limited support for individual relationships.

Our benchmarks show that VecME’s computational gains preserve the accuracy of established BME searches, although maximum-likelihood refinement produces more accurate trees in some settings, at a computational cost that limits bootstrapping at this scale [4, 28]. Pairwise distances compress the alignment and can lose information that is more fully used by likelihood-based methods [49, 50]. The practical search also uses capped sets of representatives and heuristic optimisation, while our consistency guarantee applies to nearly tree-like distances [51] and windows whose components are clades of the true tree. The approach is also supported by its agreement with FastME and its insensitivity to the number of representatives across the settings tested, but these results do not establish equivalent performance for all evolutionary histories. Crucially, we do not explore complex network evolutionary processes, such that recombination [52, 53] and horizontal gene transfer [54] continue to introduce a limitation when a single tree cannot represent the different histories of all genomic regions.

Although we focus on aligned nucleotide sequences, the search requires only pairwise distances and could therefore extend to other types of molecular data, such as the millions of protein marker genes recovered from metagenomic surveys, of which only a few thousand currently enter a tree [55]. Distances could equally come from learned embeddings from biological language models [56], and the biological interpretation of such trees would depend on what those distances capture. For sequence data, our analyses span single genes to alignments of a million sites. Continued improvements in GPU performance and memory capacity will further accelerate analysis subject to the limits imposed by Amdahl’s law. However, a single workstation GPU already provides sufficient capacity for the majority of large-scale analyses, and the growing availability of these GPUs broadens access for laboratories with limited resources.

Further improvements remain possible within the present framework. The schedule of optimisation rounds, starting tree and stopping rule were fixed in advance, and in simulations of 100,000 to one million sequences about half the search time was spent on rounds that yielded virtually no further improvement in the fitted tree. Adaptive schedules and alternative optimisation strategies could reduce this cost, making repeated inference and sensitivity analysis still more accessible as sequence databases grow. Overall, advances in evolutionary inference that closely adapt to state-of-the-art computational hardware like VecME are likely to maximise the possible benefits of modern computation to the life sciences.

## Online Methods

### Overview

VecME infers a tree from aligned sequences by searching for the tree of minimum balanced minimum evolution (BME) length (Fig. 1a). The tree is held as a Phylo2Vec vector of *N* – 1 integers [6], in which changing one entry moves one subtree (Fig. 1b,c). These moves are scored and applied in *sweeps* (Fig. 1d). The search starts from a tree of a random sample of the sequences (Fig. 1e) and is repeated on *windows* of the tree, from local to whole-tree scales, in which subtrees are treated as leaves and stand in for their sequences through *representatives* (Fig. 1f). Branch lengths and, optionally, bootstrap support is estimated last. We use the following terms throughout:

#### Sweep

One step of the search: for each subtree selected by the Phylo2Vec vector, the change in tree length of every reattachment is computed in parallel, and the best moves that do not overlap are applied together, as a batch.

#### Window

A part of the tree searched on its own: its subtrees, called components, are treated as leaves, and the rest of the tree, if any, counts as one more component, with at most *K* = 1,500 components in all, so that moves within the window are scored against the whole tree.

#### Representatives

At most *P* = 64 weighted sequences that stand for a subtree when distances between subtrees are averaged. Every sequence remains a leaf of the tree.

#### Round

One pass over windows from local windows of about 1,000 sequences up to the whole tree and back.

### Balanced minimum evolution

Given the matrix *D* of distances between *N* aligned sequences, BME scores an unrooted binary tree *T* with these sequences as leaves by its length, which Pauplin’s formula computes directly from *D* [23, 25]:

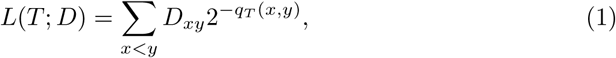

where *q_T_*(*x, y*) is the number of internal nodes on the path between leaves *x* and *y*.

### Scoring moves on Phylo2Vec vectors

Phylo2Vec encodes any rooted binary tree on *N* labelled leaves by an integer vector *v* of length *N* – 1 satisfying 0 ≤ *v_i_* ≤ 2*i* for *i* = 0, …, *N* – 2 [6]. Leaves are added in increasing order, and *v_i_* indicates the branch that splits to yield leaf *i* + 1. Under a suitable label mapping *π*, any tree has an *ordered* vector, with 0 ≤ *v_i_* ≤ *i*, in which leaf *i* + 1 forms a cherry with leaf *v_i_* when added [6, 32]. Let *v* be the ordered vector of the current tree. Setting one entry *v_i_* to another value *j* (0 ≤ *j* ≤ 2*i*) prunes the subtree containing leaf *i* + 1 and regrafts it elsewhere: values *j ≤ i* attach leaf *i* + 1 to the branch of leaf *j*, and larger values attach it to an internal branch. Every such change is an SPR move [6], and it changes the BME length by

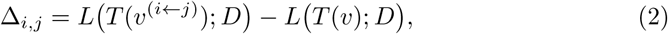

where *v*^(*i*←*j*)^ is *v* with entry *i* set to *j*, and *T* (*v*) is the unrooted tree decoded from *v*, whose leaf *a* is the sequence *π*(*a*). These changes form the matrix Δ, whose row *i* holds the moves of *S_i_*; a negative entry shortens the tree.

Because *v* is ordered, changing *v_i_* moves one fixed subtree *S_i_* (leaf *i*+1 and the later leaves attached within it) and leaves the rest of the tree, *R_i_*, unchanged, so row *i* of Δ holds the changes for regrafting a single subtree. This does not hold for an unordered vector, which is why the vector is relabelled into ordered form after every batch of moves. Rescoring every candidate tree from *D* would take *O*(*N*^4^) work in total [5]. Instead, all (*N* – 1)^2^ entries of Δ are computed exactly in *O*(*N*^2^) work (Supplementary Proposition S1.1): a first pass computes the balanced average distances between all pairs of subtrees [5], and a second pass evaluates each row in *O*(*N*) work with the SPR recurrence of Hordijk and Gascuel [1].

Existing implementations of these recurrences, such as FastME [27], reach the same *O*(*N*^2^) bound, but update a tree of linked nodes after each accepted move. Our approach keeps the tree fixed during a sweep, so that the columns of the matrix of subtree averages and the rows of Δ are each computed independently, which makes a sweep massively parallel on the GPU. Only the best move of each row is kept, so Δ is also never stored. Each row scores every regraft position of its subtree, including some that no single change of *v_i_* can reach.

The rows’ best moves that shorten the tree are then applied together, from the largest decrease down, as a batch of at most 128 moves whose paths from pruned subtree to new branch share no vertex. The vector is then relabelled in *O*(*N*). As the values in Δ hold for one move at a time, the next sweep rescores the tree, and a batch that did not shorten it is undone and the cap halved (Supplementary Algorithm S1). A sweep can move only one of the two subtrees at each branch point, about half of all SPR moves. Reversing the numbering of the leaves, on every second sweep and once more when no move improves the tree, makes the other subtrees movable, and the two numberings together cover over 90% of all SPR moves (Supplementary Section S3).

### Condensed windows

A window is a part of the tree searched on its own. Its *K* ≤ 1,500 components *S*_1_, …, *S_K_*, subtrees that together hold all *N* leaves, with the rest of the tree as one of them, become the leaves of a *K*-leaf skeleton tree *G*, and only the topology of *G* is searched. For a component *S_a_*, let 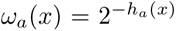 be the balanced weight of leaf *x* ∈ *S_a_*, halved at each of the *h_a_*(*x*) branchings between the root of *S_a_* and *x*, and define the condensed *K* × *K* distance matrix

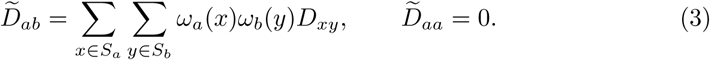

By the fixed-component condensation identity [34, Proposition 6.4.1], the full-tree objective can be decomposed as *L*(*T_G_*; *D*) = *C* + *L*(*G*; *D̃*), where *C* is independent of the skeleton topology *G*. Consequently, evaluating Equation (2) on the *K*-component skeleton *G* under *D̃* yields exact full-tree score differences across all *O*(*K*^2^) component rearrangements.

### Representative sequences

For components of thousands or millions of sequences, evaluating *D̃_ab_* over all leaf pairs would still cost *O*(*N*^2^) sequence comparisons. We therefore let at most *P* = 64 weighted sequences stand for each component and call them its representatives (Supplementary Lemma S3.1). Representatives serve only to average distances, and every sequence remains a leaf of the tree. Unlike the profiles of FastTree 2 [28], which average the character frequencies of all the sequences of a subtree and correct the distance between these averages, representatives are sequences of the component, and each distance between two of them is corrected for multiple substitutions before the weighted sum.

Representatives are chosen from the root of the component down: starting from the whole component, with weight 1, the heaviest subtree is repeatedly replaced by its two child subtrees, each with half its weight as in *ω_a_*, until there are *P* subtrees or all are single leaves. Each subtree is then represented by its shallowest leaf, the one with the fewest branchings below the subtree’s root, which carries the subtree’s whole weight. The weights equal *ω_a_* when |*S_a_*| ≤ *P*, so that *D̃_ab_* is then exact, and otherwise no subtree left unsplit carries more than 2*/*(*P* + 1) of the weight, which bounds the error in *D̃*. When the components are clades of the true tree and distances are tree-like, all skeletons are ranked identically with or without the cap on representatives, and improving moves reach the true arrangement of the components whenever distances are within a third of the shortest branch of being tree-like (Supplementary Remark S3.3 and Proposition S3.4) [51].

Aligned nucleotide sequences are held in GPU memory as bit-planes, and each pairwise distance is computed when a kernel needs it, from the counts of each pair of bases over the sites valid in both sequences. With at most *P* representatives each, a pair of components needs at most *P*^2^ distances and a window *O*(*K*^2^*P*^2^*c_D_*) work, where *c_D_* is the cost of one distance, and no *N* × *N* matrix is ever formed.

### Tree search and multi-GPU execution

Tree inference proceeds in three stages (Supplementary Algorithms S1–S3).

1. **Starting tree.** Our approach does not need a starting tree from another method, such as neighbour joining. A random sample of *n*_0_ = min(100,000, ⌊*N*/10⌋) sequences is selected and its tree is inferred by VecME itself. This is applied recursively, each sample drawing a tenth of its own sequences, until a sample of at most 1,000 sequences is reached, whose search starts from a random tree. Every remaining sequence is then attached next to its nearest sampled sequence (smallest *p*-distance).
2. **Multi-scale search.** Each round starts with local windows of about 1,000 sequences that cover the tree, all searched in parallel, then moves to progressively larger windows, up to the whole tree and back down (Fig. 1f). Each window is swept until no move shortens it, and its new arrangement is kept only if it is shorter under the window’s condensed distances. Windows searched together, in one wave, all see the rest of the tree as it stood at the start of the wave, so the result does not depend on how many GPUs share them. Rounds stop when one shortens the tree by less than 10^−6^ of the total reduction so far, or after eight rounds, and a final local pass follows.
3. **Branch lengths.** Once the search completes, all 2*N* − 3 balanced minimum-evolution branch lengths [23, 25] are estimated in *O*(*NP*^2^*c_D_*) work on the GPU. Every internal vertex is given at most *P* = 64 weighted representatives of the subtree below it, built bottom-up, and of the rest of the tree, built top-down, and the lengths follow from the balanced average distances among the three subtrees that meet at the vertex (Supplementary Section S4).

For a given alignment and random seed the search is deterministic and returns the same tree on any number of GPUs or CPU threads.

### Bootstrap support

Support was assessed with column-bootstrap alignments, each searched in the same way as the original alignment. Each bootstrap search also drew a new random sample for its starting tree, so support reflects the variability of the search as well as the resampling of sites; repeated searches on the unchanged alignment, with new random samples, measure the variability of the search alone. Support is given as the share of bootstrap trees that contain a split (exact support) and as the transfer bootstrap expectation [36].

### Simulation study

#### Data

Three simulated benchmarks were used, each with 10^3^ to 10^7^ sequences. The first, RNASim, is from the PASTA benchmark [7]: alignments of 1,596 sites simulated under a biophysical model of RNA evolution on a reference tree of 200,000 sequences. The second, JC, consists of Jukes–Cantor alignments [57] of 10,000 sites simulated on the same trees, with rescaled branch lengths. Up to 10^5^ sequences, each of five replicates is a random subset of the reference tree. The 10^6^- and 10^7^-sequence alignments of both benchmarks expand a 10^5^-sequence alignment, each sequence becoming a clade of ten closely related sequences, once for 10^6^ and twice for 10^7^, and five starting-tree samples were run on one alignment at each size (Supplementary Section S5). The third benchmark, without expansion, consists of Jukes–Cantor alignments of 10,000 sites simulated on pure-birth (Yule) trees, with five replicate trees at every size (Supplementary Section S5). Accuracy is measured by the normalized Robinson–Foulds (RF) distance [58].

#### Other phylogenetic methods

Three other programs were run on these benchmarks, each building its own starting tree (Supplementary Table S7). DIPPER [20] (v0.1.5), which builds trees on the GPU by placement and divide-and-conquer, ran on all three benchmarks up to 10^7^ sequences with the options `-i m -o t -d 2 --force-binary`. FastTree [28] (v2.2.0, multithreaded build) and VeryFastTree [29] (v4.0.5) ran up to 10^5^ sequences with the options `-nt -fastest -nosupport`, with -nocat on the Jukes–Cantor alignments, and either with their maximum-likelihood phase (ML) or without it (ME, `-noml`). At *N* = 10^4^ the two CPU programs were also started from a supplied random tree (Supplementary Table S8).

#### Comparison with FastME

FastME [27] (v2.1.6.3) minimises the same criterion with SPR moves applied one at a time. Both programs were given the same Jukes–Cantor distance matrix, computed by VecME, for 475 alignments: Jukes–Cantor alignments of 1,000 to 10,000 sequences and RNASim alignments of 1,000 to 5,000, including random subsets of the 10^6^-sequence alignments. Three starting trees were used: each program’s own (for FastME, BIONJ followed by NNI and SPR moves, rerun from its output until the tree stopped changing), the same random tree for both, and, for VecME, FastME’s final tree. To check the SPR moves that sweeps do not examine, FastME’s SPR search was also run from each VecME tree. The length of every output tree was recomputed in double precision from the full distance matrix by a separate program that shares no code with either search (Supplementary Section S5; Supplementary Table S3).

#### Support

Support came from 64 bootstrap replicates for RNASim at 10^5^ and 10^6^ sequences and for one Yule-tree simulation of 10^6^ sequences, each with eight repeated searches on the unchanged alignment.

#### Alignment length

Two further sets of Jukes–Cantor alignments were simulated on the trees of the JC benchmark. Shorter alignments, of 10^3^ sites at 10^4^ sequences, were run with every program (Fig. 2d). Longer alignments, of 10^5^ and 10^6^ sites at 10^4^ sequences, test whether the remaining error comes from the search or from the data: the inferred and true trees were scored on the full distance matrix, without windows or representatives, and an inferred tree shorter than the true tree shows that the error lies in the criterion and the data rather than in the search (Supplementary Table S9).

#### Cap on representatives

To test the cap on representatives, the RNASim and JC runs were repeated with *P* set to 16, 32, 128 and 256, with five replicates at 10^4^ and 10^5^ sequences and one at 10^6^. Each tree was compared with the true tree and with the *P* = 64 tree of the same alignment and seed, and a second *P* = 64 run with a different seed gives the difference due to the search alone. Tree lengths were scored independently of the search, exactly at 10^4^ sequences and with a common cap of 1,024 representatives above, where exact scoring exceeds host memory (Supplementary Section S3; Supplementary Table S1).

### SARS-CoV-2 study

#### Data

Nine pandemic-scale simulations of the CMAPLE benchmark [22], alignments of 10^5^ to 5 × 10^5^ sequences simulated by its authors with AliSim on random Yule–Harding trees with mean branch lengths of 5 × 10^−5^, 10^−4^ and 1.5 × 10^−4^ substitutions per site, were analysed together with the public alignment of 2,072,111 SARS-CoV-2 genomes assembled by Viridian [8] (29,903 sites). In the genomes, characters other than A, C, G and T were treated as missing. Distances were Jukes–Cantor and all other settings were those of the simulation study.

#### Other phylogenetic methods

CMAPLE (v2.0.0) was run with default settings on 12 threads, on the simulations and on the genomes. The trees of the simulations were also compared against the archived MAPLE [21] trees of the benchmark (Zenodo, v1.0.0; doi:10.5281/zenodo.11003148), whose times are the wall times of the archived run logs (MAPLE v0.1.4, on hardware not stated there).

#### Support

Support came from 64 bootstrap replicates for the 10^5^-sequence simulation with mean branch length 10^−4^ and from 100 replicates for the genomes, each with eight repeated searches on the unchanged alignment.

#### Variants and resolution

A variant is the set of genomes with its Pango label or that of a descendant lineage, and its branch is the longest branch whose clade differs from that set by the fewest genomes, to within ten. To summarise how finely each genome is placed, we rooted the tree on an early lineage A genome, took the smallest clade containing each genome with transfer support of at least 70% and a branch of at least half a substitution, and counted the genomes of that clade sampled within 15 days of it, leaving out genomes without a complete sampling date (Supplementary Section S5).

### SILVA study

#### Data

SILVA Release 144 [9] contains 9,183,096 aligned small-subunit (SSU) rRNA sequences. We kept the 1,600 alignment columns most occupied in the first 50,000 sequences and treated gaps and characters other than A, C, G and T/U as missing. The 236,853 sequences with fewer than 1,200 valid sites in these columns (2.6%) were left out of the search. Of each group of identical sequences among the rest, VecME searched two and attached the others to them with zero-length branches, so the search resolved 4,212,929 distinct sequences. Each short sequence was then attached with a zero-length branch next to its nearest searched sequence (smallest *p*-distance over shared valid sites, which ranks pairs as the Jukes–Cantor distance does). Distances used the eigenvalue GTR + Γ estimator [59], with the six exchangeabilities and the Gamma shape fitted once to the full alignment (*α̂* = 1.57), without a tree, by maximum composite likelihood over random sequence pairs (Supplementary Section S4; Supplementary Table S2). All other settings were those of the simulation study.

#### Support

Support came from 100 column-bootstrap replicates, each with the same fitted model, and is given as the transfer bootstrap expectation only. Support and taxonomic scores refer to the 4,212,929 distinct sequences, each group of identical sequences being represented by its first sequence with the group’s most common phylum and genus. Whether the Archaea form one group, and whether the Eukaryota group with the Asgard and TACK archaea, were decided in each tree by the branch that best separates these sequences from the rest, allowing 2% of the archaeal sequences on the wrong side.

#### Taxonomic agreement

Agreement with a taxonomic group *g* is the highest F_1_ = 2|*S* ∩ *g*|/(|*S*| + |*g*|) over the sides *S* of all splits of the tree, and each SILVA taxon, including the Eukaryota of Fig. 4d, is placed at the branch that attains it. For the comparison with genome-based taxonomy, the 19,777 sequences with a Genome Taxonomy Database [38] classification were scored in the full tree and in trees of those sequences alone, built by VecME and by FastTree [28] with and without its maximum-likelihood phase (Supplementary Table S15).

#### Reproducibility and sensitivity

Reproducibility was assessed by three further searches with different random seeds. Sensitivity to the choice of sequences was assessed by repeating the search without one group of sequences (48 searches): each phylum of at least 10,000 sequences; all organelle sequences, DPANN archaea, or fast-evolving lineages (organelles, CPR bacteria and DPANN archaea); or a category of sequences: by origin from a genome or a gene record, by length, or by organism class (SILVA’s organism name as metagenome, uncultured, unnamed isolate or named species), each class left out or kept alone. Each tree was compared with the reference tree restricted to the same sequences by the normalised Robinson–Foulds distance, counting splits with at least two sequences on each side, and so were the repeat searches; ΔRF is the difference from the repeat searches’ mean (for a repeat search, the mean of the other two).

### Implementation

All algorithms presented here (VecME v0.1.0) were implemented in C++17 and CUDA, using OpenMP for CPU threads and `cxxopts` (v3.2.1) for the command-line interface, and built with CMake (v4.5.1). The GPU code supports NVIDIA GPUs from the Turing to the Blackwell architecture (compute capability 7.5 to 12.0). Building from source requires a C++17 compiler with OpenMP and, for the GPU code, CUDA 12 or newer. The program runs on one or more NVIDIA GPUs or, without a usable GPU, on CPU threads. Unit tests were written using `GoogleTest` (v1.18.0), and tests of the command-line program using `pytest` (v9.2.0). An implementation is available at: https://github.com/sbhattlab/vecme, with installation instructions, documentation of the models and options, and example data, under the GNU Lesser General Public License, version 3.0.

### Hardware and timing

VecME 0.1.0 ran on a workstation with one NVIDIA RTX A6000 GPU and an AMD Ryzen Threadripper PRO 5995WX processor for the comparison with FastME, the pandemic-scale simulations, the alignment-length study, the bootstrap support of the simulations and the SARS-CoV-2 tree of Fig. 3b, and on one NVIDIA B200 GPU for the second timing of the FastME comparison (Supplementary Table S3). The scaling benchmarks, the cap on representatives, the bootstrap and repeated searches of the SARS-CoV-2 genomes and the SILVA study used an earlier version of the code, which read a pre-packed copy of the alignment, on one B200 GPU and 12 CPU threads, as did DIPPER; its eight-GPU times of the SARS-CoV-2 and SILVA trees were measured on one node with eight B200 GPUs. Times are whole runs, from reading the input to writing the tree. Host memory is the peak resident memory of each process.

FastTree and VeryFastTree ran on 64 cores of a node with two Intel Xeon 6960P processors, and FastME on one thread of the workstation’s processor, 16 alignments at a time. CMAPLE runs were performed on 12 threads of the A6000 workstation for the SARS-CoV-2 genomes.

## Data availability

No new sequence data were generated for this study. The RNASim alignments are from the PASTA benchmark [7], and the other simulated alignments were generated as described in Methods. The pandemic-scale simulations and their MAPLE trees are available from Zenodo (v1.0.0; doi:10.5281/zenodo.11003148), as are the SARS-CoV-2 alignment (doi:10.5281/zenodo.12733488) and its maximum-likelihood tree (doi:10.5281/zenodo.15546527). SILVA Release 144 [9] is available from https://www.arb-silva.de. The record of every run behind the figures and tables, the trees inferred in the SILVA, SARS-CoV-2, pandemic-scale, sequence-length and calibration analyses, the true and random starting trees of the simulated datasets, and the tables built from them are available from Zenodo (https://doi.org/10.5281/zenodo.24690825).

## Code availability

VecME is available at https://github.com/sbhattlab/vecme under the GNU Lesser General Public License, version 3.0. The version used in this study (0.1.0) is archived at Zenodo (https://doi.org/10.5281/zenodo.24691281).

## Acknowledgements

SB acknowledges support from the Novo Nordisk Foundation via The Novo Nordisk Young Investigator Award (NNF20OC0059309). SB acknowledges support from The Eric and Wendy Schmidt Fund For Strategic Innovation via the Schmidt Polymath Award (G-22-63345), which also supports NS, HBHZ, and FMAn. SB and FMAa acknowledge support from the Novo Nordisk Foundation via the Global Pathogen Analysis Platform (GPAP) (NNF26SA0109818) which also supports NS, MPK, and HBHZ.

NMF acknowledges funding from Wellcome Trust (226727/Z/22/Z), Community Jameel, and the National Institute for Health and Care Research (NIHR) Health Protection Research Unit in Health Analytics and Modelling (NIHR207404).

MPK acknowledges funding from the Carlsberg Foundation grant CF26-0553. MAS is supported through US National Institutes of Health grant R01 AI153044. CAD is funded by the UK National Institute for Health and Care Research (NIHR) Health Protection Research Unit in Emerging and Zoonotic Infections (NIHR207393). The views expressed are those of the author(s) and not necessarily those of the UK NIHR or the UK Department of Health and Social Care.

SB, NS acknowledge a free trial Antigravity subscription. SB, NS, FMAn, HBHZ, MK, and DD acknowledge the Anthropic Claude Life Sciences Program. SB, HBHZ acknowledge OpenAI’s GPT Rosalind program. We acknowledge computing resources from Imperial College London (HX2 cluster), from Johns Hopkins University (Skipjack Cluster, via the Schmidt Foundation) and from DTU Compute and the Danish Centre for AI Innovation (DCAI) Gefion. We acknowledge Chris de la Force from Imperial College IT and the School of Public Health.

## Author contributions

SB and MJP conceived and designed the study. SB and NS wrote the original research code, and NS wrote the released software. NS made the figures. NS and SB performed manual code and analysis checks. SB, NS, MPK and DD drafted the main manuscript, and SB, NS and MJP drafted the supplementary information. NS, DD, MPK, and HBHZ edited the main manuscript, and DD, MPK, and HBHZ supervised the work. All authors reviewed and commented on the paper.

