## Supplementary Information for "Vectorised tree search for evolutionary inference of millions of sequences"

### Supplementary Material

### S1 Scoring every coordinate replacement in quadratic time

A tree with $N$ leaves has $O(N^2)$ subtree-prune-and-regraft (SPR) neighbours, so scoring each independently would require at least cubic work per sweep. Desper and Gascuel avoided this for nearest-neighbour interchanges (NNIs) by precomputing a quadratic table of balanced average distances between subtrees, allowing each interchange to be scored in constant time [1]. Hordijk and Gascuel extended these recurrences to SPR moves, so that the entire SPR neighbourhood is scored in $O(N^2)$, the time needed to build the table [2, 3].

VecME exploits the same recurrence within the Phylo2Vec representation. Each tree is encoded as an ordered integer vector, and a sweep computes the table $\Delta_{i,j}$ of objective changes resulting from every admissible single-coordinate replacement. For a fixed coordinate $i$, varying its value $j$ corresponds to regrafting the same subtree onto different attachment edges. The Hordijk–Gascuel recurrence therefore applies to each row, and Proposition S1.1 shows that the whole table is computed exactly in $O(N^2)$ time. Which SPR neighbours a coordinate sweep reaches, and which it misses, is recorded in Section S3.

We use the notation of Methods: $v$ is an ordered Phylo2Vec vector ($0 \leq v_i \leq i$) with label mapping $\pi$, $T(v)$ is its unrooted tree, $L(T; D)$ is the BME length (Equation (1)), and $\Delta_{i,j}$ is the change in length when $v_i$ is set to $j$, $0 \leq j \leq 2i$ (Equation (2)). In decoding, leaf $i + 1$ is attached to the edge labelled $v_i$, where a pendant edge carries the label of its leaf [4]. Distances between leaves are $D_\pi[a, b] = D[\pi(a), \pi(b)]$.

**Proposition S1.1** (Exact quadratic-time coordinate scoring) *Let $v$ be an ordered Phylo2Vec vector with $N$ leaves, and suppose entries of $D_\pi$ are accessible in constant time. Then all $(N-1)^2$ coordinate differences $\Delta_{i,j}$ can be computed exactly in $O(N^2)$ arithmetic operations and $O(N^2)$ storage.*

*Proof* Let $T = T(v)$. The balanced average distances between all pairs of subtrees of $T$ can be precomputed in $O(N^2)$ time and storage using the standard binary-tree recurrence [1, 2].

Fix a coordinate $i \geq 1$. Let $S_i$ contain leaf $i+1$ and all later leaves inserted onto pendant edges of leaves in $S_i$ in the Phylo2Vec construction process. Specifically, $S_i$ contains all $j$ such that defining the sequence $k_m$ such that $k_0 = j$ and $k_{m+1} = v_{k_m-1}$, there is some $x$ such that $k_x = i + 1$.

Changing the value of $v_i$ can result in the tree no longer being ordered. In particular, for $v_i > i$, the leaf $i + 1$ will be appended to an internal edge of the existing tree. However, all subsequent nodes will still be appended to pendant edges, meaning that the tree $S_i$ will remain the same, as will the remaining tree $R_i$ left when $S_i$ is pruned (and its attachment vertex is suppressed). Note that this result would not hold if the original vector $v$ was not ordered, as the attachment of leaf $i + 1$ to an internal node changes the label assigned to each internal edge of the tree (which is only irrelevant if all subsequent nodes are attached to pendant edges, whose label is always equal to the corresponding leaf).

Thus, each value $j$ specifies an attachment edge $e_i(j)$ of $R_i$, obtained by first calculating the labelling at step $i$ of the construction algorithm and tracking the corresponding edge through subsequent insertions. This results in an $O(N^2)$ matrix containing the label of each edge at each step of the algorithm where it was present, which takes $O(N^2)$ time to compute ($O(N)$ updates per step). Hence every $T(v^{(i \leftarrow j)})$ is obtained by regrafting the same subtree $S_i$ onto an edge of $R_i$.

Given the precomputed balanced distances, the exact BME SPR recurrence evaluates all regraft positions of a fixed subtree in $O(N)$ time, using constant work per traversed edge [2]. Thus each coordinate row costs $O(N)$, and doing so for all $N - 1$ rows costs $O(N^2)$ in total. Since the recurrence gives exact BME objective differences, every computed $\Delta_{i,j}$ equals the change in the full objective. $\square$

##### ***The recurrences.***

Assume $T$ is an unrooted binary tree with $N \geq 4$ leaves, and let $e = \{r_1, r_2\}$ be an internal edge. Orient $T$ away from $e$: the *parent* of a node is its neighbour closer to $e$, and its *children* are its remaining neighbours. Thus $r_1$ and $r_2$ have no parent, and every internal node has exactly two children. Descendants and ancestors are defined accordingly; in particular $r_2$ is not a descendant of $r_1$. Call two distinct nodes *unrelated* if neither is an ancestor of the other. For distinct nodes $x, y$, let $T_x^y$ be the subtree, rooted at $x$, that contains $x$ once the first edge on the path from $x$ to $y$ is deleted, and for a leaf $z$ of $T_x^y$ let $h_x(z)$ count the internal vertices on the path from $x$ to $z$, $x$ included. The table of balanced distances is

$$A[x, y] = \sum_{z \in T_x^y} \sum_{w \in T_y^x} 2^{-h_x(z) - h_y(w)} D_\pi[z, w], \qquad A[x, x] = 0,$$

with sums over leaves, so that $A[x, y] = D_\pi[x, y]$ for distinct leaves. If $x$ and $y$ are unrelated, $T_x^y$ and $T_y^x$ are the subtrees below them. If $p$ is an ancestor of $s$, $T_s^p$ is the subtree below $s$, and $T_p^s$ is the rest of the tree seen from $p$: $p$ and every node not below its child towards $s$. The orientation fixes only the order in which Phases 1 and 2 compute the entries.

*Phase 1 (bottom-up).* Visit the internal nodes children first (post-order). On visiting $p$, with children $c_1, c_2$, compute for every leaf or previously visited node $s$ that is not a descendant of $p$

$$A[p, s] = A[s, p] = \tfrac{1}{2}\big(A[c_1, s] + A[c_2, s]\big). \tag{S1}$$

The right-hand side is known: $s$ is unrelated to $c_1$ and $c_2$, since their ancestors other than $p$ are visited after $p$, and the entry for two unrelated nodes is computed when the later of the two is visited (or is $D_\pi$ if both are leaves). After Phase 1, $A[x, y]$ is therefore known for every unrelated pair $x, y$, including $r_1, r_2$. There are $N - 2$ visits of cost $O(N)$, so Phase 1 costs $O(N^2)$.

*Phase 2 (top-down).* Visit the internal nodes parents first (pre-order), starting from $r_1$ and $r_2$. On visiting $p$, with children $c_1, c_2$ and parent $p^*$ (for $r_1$ and $r_2$, the other of the two), compute for every $s \in \{c_1\} \cup \mathrm{desc}(c_1)$

$$A[p, s] = A[s, p] = \tfrac{1}{2}\big(A[p^*, s] + A[c_2, s]\big), \tag{S2}$$

and symmetrically for $s \in \{c_2\} \cup \mathrm{desc}(c_2)$, with $c_1$ and $c_2$ exchanged. Here $A[c_2, s]$ is known from Phase 1, as $c_2$ and $s$ are unrelated. So is $A[p^*, s]$ when $p$ is $r_1$ or

$r_2$; otherwise $p^*$ is an ancestor of $s$ and $A[p^*, s]$ was computed when $p^*$ was visited. Phase 2 thus gives $A[p, s]$ for every ancestor–descendant pair, again in $O(N^2)$, and every entry of $A$ is known after $O(N^2)$ work.

For row $i \geq 1$, let $u_0$ be the vertex at which $S_i$ is attached and $O$ the part of $R_i$ reached through one of its other two neighbours (writing $S_i$ and $O$ also for their root vertices adjacent to $u_0$ when indexing $A$). The edge of $R_i$ formed by suppressing $u_0$ gives $\Delta_{i,j} = 0$. Along any simple path $u_0, u_1, u_2, \ldots$ into the opposite part of $R_i$, at an internal vertex $u_m$ let $b$ be either of the two neighbours ahead (whose edge $\{u_m, b\}$ receives $S_i$, and which becomes $u_{m+1}$ if internal), $b'$ the other neighbour ahead, and $Q_m$ the part of $R_i$ left behind, with $Q_1 = O$. The tree length then differs from that of $T$ by

$$\delta_m = \delta_{m-1} + \tfrac{1}{4}\big(A[Q_m, b'] + A[S_i, b] - A[b, b'] - A[S_i, Q_m]\big), \qquad \delta_0 = 0,$$

which is $\Delta_{i,j}$ when $\{u_m, b\}$ is the edge named by a value $0 \leq j \leq 2i$; an edge created by a leaf inserted after $i + 1$ carries no such value, and its score is that of the same regraft move (Section S3). For $m = 1$ it is the interchange formula of Desper and Gascuel [1]. The two balanced averages involving $Q_m$ are not entries of $A$, but each follows in constant time [2]:

$$A[S_i, Q_{m+1}] = \tfrac{1}{2}\big(A[S_i, Q_m] + A[S_i, b']\big), \qquad A[Q_m, b'] = A[u_{m-1}, b'] + 2^{-m}\big(A[O, b'] - A[S_i, b']\big).$$

The correction in the second removes $S_i$, which the table still counts at $u_0$, and gives its weight to $O$. Both directions out of $u_0$ are followed, every edge of $R_i$ is reached once, and a row costs $O(N)$.

The practical advantage of Proposition S1.1 is not just its $O(N^2)$ complexity, which pointer-based SPR algorithms also achieve [3], but its suitability for GPU parallelisation. Rather than sequentially traversing pointers in a changing tree, our formulation uses array passes over a fixed tree. The table $A$ is filled with one GPU thread per column, in the two phases above. The $N - 2$ nontrivial rows of $\Delta$ are then independent, each traversing a fixed subtree $R_i$ with the same read-only table, so GPU thread blocks evaluate them concurrently, each keeping only its best improving move. What GPU execution does not remove is the quadratic memory requirement.

### S2 Condensed representation

Proposition S1.1 needs the full $N \times N$ distance matrix and quadratic work per sweep. At $N = 10^7$ neither is available and the matrix alone has $10^{14}$ entries. VecME therefore never rearranges the whole tree at once. It holds most of the tree fixed and searches over how a bounded number of fixed pieces are connected, so that the evaluator runs on a tree with $K \leq 1{,}500$ leaves rather than $N$.

A window partitions the leaves into $K$ rooted components $S_1, \ldots, S_K$: rooted subtrees of the current tree (including single leaves), and, for a local window, its entire complement oriented away from the window as one further component. Contracting each component to a single leaf turns the current tree into the *skeleton* $G$, an unrooted binary tree on $K$ leaves. Conversely, any skeleton on these $K$ leaves expands to a full tree $T_G$ by reinserting the components at its leaves. Rearranging the skeleton while the components stay fixed is the search move of a block. For $x \in S_a$ let $h_a(x)$ count the branching vertices from the root of component $a$ to $x$, that root included, and let $\omega_a(x) = 2^{-h_a(x)}$. These balanced weights sum to one over $S_a$, and a singleton has weight one. The *condensed matrix* is

$$\widetilde{D}_{ab} = \sum_{x \in S_a} \sum_{y \in S_b} \omega_a(x)\, \omega_b(y)\, D_{xy}, \qquad \widetilde{D}_{aa} = 0.$$

Pardi [5, Proposition 6.4.1] showed that

$$L(T_G; D) = C + L(G; \widetilde{D}), \tag{S3}$$

with $C$ independent of $G$. To see this, consider $x \in S_a$ and $y \in S_b$ with $a \neq b$. The path from $x$ to $y$ in $T_G$ passes $h_a(x)$ branching vertices inside component $a$, then the $q_G(a, b)$ internal vertices of the skeleton, then $h_b(y)$ inside component $b$, so its weight factorises as $2^{-q_{T_G}(x,y)} = 2^{-q_G(a,b)}\, \omega_a(x)\, \omega_b(y)$. Multiplying by $D_{xy}$ and summing over $x \in S_a$ and $y \in S_b$ gives $2^{-q_G(a,b)} \widetilde{D}_{ab}$. A pair of leaves inside one component never leaves it, so its contribution is the same for every $G$ and goes into $C$.

Any rearrangement of $G$ therefore changes the full $N$-leaf objective by the same amount as the $K$-leaf skeleton objective:

$$L(T_{G'}; D) - L(T_G; D) = L(G'; \widetilde{D}) - L(G; \widetilde{D}).$$

Condensation thus reduces the search over the connections among $K$ arbitrarily large subtrees to a $K$-leaf BME problem: Proposition S1.1 applied to $(G, \widetilde{D})$ scores every coordinate replacement of the skeleton exactly, with the same GPU passes, in $O(K^2)$ rather than $O(N^2)$ work and storage. Because the components need only partition the leaves along tree edges, the rest of the tree outside a window can be one of them, so local rearrangements are scored against the full tree.

A window rearranges only the connections *between* its components, never the topology *within* them, so the search cycles across scales, as in multigrid solvers [6] (Fig. 1f; Algorithm S3): fine windows rearrange single leaves, coarser windows rearrange large clades up to the backbone of the whole tree, and returning to finer scales revises boundaries held fixed earlier. Condensation does not, however, make forming $\widetilde{D}$ cheap: components can contain millions of leaves, and averaging all $|S_a|\,|S_b|$ leaf pairs would require up to $O(N^2)$ sequence comparisons. The next section reduces this to $O(K^2P^2)$.

### S3 Representatives and consistency of the condensed objective

Equation (S3) is exact when $\widetilde{D}_{ab}$ is evaluated over all $|S_a|\,|S_b|$ leaf pairs, but in coarse and whole-tree windows this reaches $O(N^2)$ pairs. Instead of expanding a component down to all of its leaves, which can number millions, we expand it only down to at most $P$ of them, its *representatives*, which carry nonnegative masses $P_a(x)$ that sum to one ($P_a(x) = 0$ for leaves that are not representatives). When $|S_a| \leq P$ every leaf of the component is a representative and $P_a = \omega_a$, the exact balanced weights. When $|S_a| > P$ the representatives are a strict subset. They serve only to average distances, and every leaf of $S_a$ remains in the tree. The capped condensed distance between two components,

$$\widehat{D}_{ab} = \sum_{x \in S_a,\, y \in S_b} P_a(x) P_b(y) D_{xy},$$

then averages over at most $P^2$ sequence pairs regardless of component size. We use $P = 64$ in all our analyses.

**Lemma S3.1** (Mass-preserving frontier coarsening) *Start with mass one at a binary component root. Repeatedly expand the unresolved subtree of largest mass, replacing mass $m$ with two child masses $m/2$. Stop when the resolved leaves and unresolved subtrees, the frontier $\mathcal{F}_a$, number $P$, or all leaves are resolved. Assign each remaining subtree's entire mass to one descendant leaf, its representative, and let every resolved leaf represent itself. In exact arithmetic, the resulting masses $P_a$ sum to one and are exact for components with at most $P$ leaves. For larger components they are the balanced weights of the tree formed by contracting the unresolved subtrees to their representatives.*

*Proof* Each expansion replaces mass $m$ by $m/2 + m/2$, preserving total mass one. Because each expansion increases the frontier size by one and a binary component with $|S_a| \leq P$ leaves has $|S_a| - 1$ internal vertices, all leaves are resolved at frontier size $|S_a| \leq P$. Contracting each remaining unresolved subtree removes its internal divisions and assigns its root mass to its chosen representative. $\square$

Consequently, evaluating a skeleton with $\widehat{D}$ is exact for the contracted surrogate tree obtained by collapsing unresolved subtrees, which generally differs from the full tree whenever any component, including the outside component of a local window, exceeds $P$ leaves. In the implementation the representative of an unresolved subtree is its leaf closest to the root of that subtree.

For arbitrary distances, the discrepancy $\varepsilon_{ab} = |\widehat{D}_{ab} - \widetilde{D}_{ab}|$ is controlled by cross-distance variation across unresolved subtrees. For an unresolved subtree $u$ in the frontier $\mathcal{F}_a$, let $m_a(u)$ be its mass, $r(u)$ its representative, $X_u$ its leaves and

$$\Omega_{a|b}(u) = \max_{x \in X_u,\, y \in S_b} |D_{xy} - D_{r(u)y}|.$$

Replacing $\omega_a$ by $P_a$ and $\omega_b$ by $P_b$ in succession and applying the triangle inequality gives

$$|\widehat{D}_{ab} - \widetilde{D}_{ab}| \leq \sum_{u \in \mathcal{F}_a} m_a(u) \Omega_{a|b}(u) + \sum_{u \in \mathcal{F}_b} m_b(u) \Omega_{b|a}(u), \tag{S4}$$

and the resulting error in a skeleton score difference $\widehat{\Delta} = L(G'; \widehat{D}) - L(G; \widehat{D})$ relative to $\Delta = L(G'; \widetilde{D}) - L(G; \widetilde{D})$ satisfies

$$|\widehat{\Delta} - \Delta| \leq \sum_{a<b} \left| 2^{-q_{G'}(a,b)} - 2^{-q_G(a,b)} \right| \varepsilon_{ab}.$$

Equation (S4) shows what the cap can cost: each unresolved subtree contributes its mass times the spread of its leaves' distances to the other component. A largest-mass-first expansion keeps every such mass at most $2/(P+1)$: because the masses of expanded subtrees never increase, every representative carries at least half the mass of any subtree left unresolved, and the $P$ masses sum to one. As masses are powers of two, at $P = 64$ no unresolved subtree carries more than one sixty-fourth of its component's mass, and any component with at most $P$ leaves is represented exactly. We now show that this error does not affect consistency: the result of Bordewich *et al.* [8] for the full problem carries over to the problem solved inside each window, with the cap or without.

Let $T^\star$ be an unrooted binary tree on the leaf set $X$, $|X| = N$, with strictly positive edge lengths $\ell$, let $D^\star$ be its tree metric (that is, $D^\star_{ab}$ is the length of the shortest path from leaf $a$ to leaf $b$), and let $D$ be a symmetric distance with $D_{xx} = 0$ and

$$\|D - D^\star\|_\infty = \max_{x,y} |D_{xy} - D^\star_{xy}| \leq \varepsilon. \tag{S5}$$

A partition $S_1, \ldots, S_K$ of the leaves, $K \geq 3$, is a *clade partition* of $T^\star$ if every component is a clade of $T^\star$, that is, one side of some edge $e_a$ of $T^\star$; a single leaf is the side of its pendant edge. Write $r_a$ for the endpoint of $e_a$ inside $S_a$. A *weighting* of component $a$ is any probability distribution $\rho_a$ on its leaves, such as the balanced weights $\omega_a$ of Section S2 or the capped masses $P_a$ of Lemma S3.1. Write $\bar{D}_{ab} = \sum_{x \in S_a} \sum_{y \in S_b} \rho_a(x)\rho_b(y)D_{xy}$ for the condensed matrix under a weighting, so that $\bar{D} = \widetilde{D}$ under the balanced weights and $\bar{D} = \widehat{D}$ under the capped masses, and $\bar{D}^\star$ for the same average of $D^\star$. Finally, the *skeleton of* $T^\star$, written $G^\star$, is what remains of $T^\star$ when every component is contracted to a single leaf: its pendant edges are the $e_a$ and its internal edges are the edges of $T^\star$ that lie inside no component.

**Lemma S3.2** (Condensation preserves near-additivity) *Let $S_1, \ldots, S_K$ be a clade partition of $T^\star$ with arbitrary weightings $\rho_a$. Then $\bar{D}^\star$ is the tree metric of $G^\star$ with the internal edge lengths of $T^\star$ and pendant edge lengths $\ell(e_a) + h^\star_a$, where $h^\star_a = \sum_{x \in S_a} \rho_a(x)\, d^\star(r_a, x)$ is the mean depth of component $a$ under its weighting, and $\|\bar{D} - \bar{D}^\star\|_\infty \leq \varepsilon$.*

*Proof* Let $x \in S_a$ and $y \in S_b$ with $a \neq b$. Because $S_a$ and $S_b$ are clades on opposite sides of $e_a$ and $e_b$, the path from $x$ to $y$ in $T^\star$ runs from $x$ to $r_a$, along $e_a$, along edges of $T^\star$ contained in no component, along $e_b$, and from $r_b$ to $y$. Therefore, $d^\star(x, y) = d^\star(x, r_a) + \ell(e_a) + d_{G^\star}(a, b) + \ell(e_b) + d^\star(r_b, y)$, where $d_{G^\star}(a, b)$ is the length of the internal path between leaves $a$ and $b$ of $G^\star$. Multiplying by $\rho_a(x)\rho_b(y)$, summing over $x \in S_a$ and $y \in S_b$, and using $\sum_{x \in S_a} \rho_a(x) = 1$ gives $\bar{D}^\star_{ab} = (\ell(e_a) + h^\star_a) + d_{G^\star}(a, b) + (\ell(e_b) + h^\star_b)$, the stated tree metric. Finally, $\bar{D}_{ab} - \bar{D}^\star_{ab} = \sum_{x \in S_a} \sum_{y \in S_b} \rho_a(x)\rho_b(y)(D_{xy} - D^\star_{xy})$ is a convex combination of numbers of modulus at most $\varepsilon$. $\square$

**Remark S3.3** (The cap has no effect on tree metrics) *If $D = D^\star$ and the components are clades of $T^\star$, Lemma S3.2 shows that the weightings enter $\bar{D}$ only through the pendant lengths $h^\star_a$. Adding a constant $c$ to every distance from leaf $a$ of a binary skeleton changes $L(G; \bar{D})$ by $c \sum_{b \neq a} 2^{-q_G(a,b)} = c$ for every $G$, so score differences and the ranking of all skeletons are* *the same under $\widetilde{D}$ and $\widehat{D}$. The cap therefore affects search only through the non-additive part of $D$.*

Let $\mu$ be the smallest edge length of $T^\star$, pendant edges included. Bordewich, Gascuel, Huber and Moulton [8] prove that if $\|D - D^\star\|_\infty < \mu/3$, then every tree $T \neq T^\star$ admits an SPR move that strictly decreases $L(\,\cdot\,; D)$ and creates a clade of $T^\star$ (their Theorem 5.2). Hence $T^\star$ is the unique minimiser of $L(\,\cdot\,; D)$ (their Corollary 5.3), and a search that accepts improving SPR moves ends at $T^\star$.

**Proposition S3.4** (Consistency of condensed search) *Let $S_1, \ldots, S_K$ be a clade partition of $T^\star$ with arbitrary weightings, capped or not, and suppose $\varepsilon < \mu/3$. Then $G^\star$ is the unique minimiser of $L(G; \bar{D})$ over skeleton topologies, and every skeleton $G \neq G^\star$ admits an SPR move that strictly decreases $L(G; \bar{D})$, so any sequence of improving SPR moves among the components ends at $G^\star$. If moreover each component carries the topology of $T^\star$ restricted to $S_a$ and the balanced weights, then $T^\star$ is the unique minimiser of $L(T_G; D)$ over all trees with the given components, and the same moves strictly decrease $L(T_G; D)$ and end at $T^\star$.*

*Proof* By Lemma S3.2, $\bar{D}$ is within $\varepsilon$ of the tree metric of $G^\star$, every internal edge of $G^\star$ has length at least $\mu$, and every pendant edge has length $\ell(e_a) + h_a^\star \geq \mu$. Theorem 5.2 and Corollary 5.3 of [8], applied to $G^\star$ and $\bar{D}$, give the statements about skeletons. With the balanced weights $\bar{D} = \widetilde{D}$, and with correct component topologies Equation (S3) transfers them to the full tree. $\square$

For the skeleton statements only the leaf sets of the components need to be clades of $T^\star$; their internal topology and their weightings are arbitrary. The cap on representatives therefore costs nothing in consistency, and by Remark S3.3 it affects the search only through the non-additive part of $D$, which it averages over fewer sequence pairs (Table S1 compares the resulting differences between trees with those between searches with different seeds). The proposition says that a window repairs a wrong skeleton above correct clades, resolved or not, and leaves a correct skeleton unchanged. It does not cover a window whose component leaf sets are themselves wrong; resolving those is the role of the finer passes of the V-cycle. Nor does it cover the SPR moves that neither labelling examines (next paragraph): the proposition guarantees an improving move among all SPR moves, so a window can still stop at a wrong skeleton if all of its improving moves are unexamined ones.

##### *Which rearrangements a sweep examines.*

The SPR moves examined in a sweep depend on which subtrees the sweep can prune and where it can reattach them. Under an ordered labelling, each coordinate $i \geq 1$ selects a subtree $S_i$ for pruning, and of the two children of the corresponding internal vertex, $S_i$ is the one that excludes the smallest leaf below that vertex. The coordinate values $0 \leq j \leq 2i$ identify only the $2i + 1$ reattachment edges present after leaves $0, \ldots, i$ have been inserted. The recurrence in Section S1, however, already traverses the entire remaining tree, allowing the implementation to score every reattachment edge in the same pass. Reversing the labelling selects the opposite child at each internal vertex. Together, the two labellings can therefore prune every subtree directed away from the encoding root except the root's two children, and neither labelling prunes a subtree containing the root. On random trees with 8 to 20 leaves, one labelling reached about half of the $2(N-3)(2N-7)$ distinct SPR neighbours, and the two together reached 92–94%. Restricting reattachment to edges named by coordinate values reduced coverage to 27–33% with one labelling and 52–56% with both. This partial and ordering-dependent coverage is consistent with the finding that the number of differing Phylo2Vec coordinates between two trees has no direct relationship with their rooted SPR distance, even when minimised over leaf orderings [9]. Because the root used to encode a window as a vector changes from one window to the next, a later window can examine moves missed by an earlier one. In the FastME comparison (Table S3), an exhaustive SPR search starting from our final trees reduced tree length by only 0.8 ppm on average.

### S4 Implementation details

The search has three levels: the core step optimises one Phylo2Vec vector (Algorithm S1), a window condenses part of the tree into such a vector and writes the result back (Algorithm S2), and a schedule chooses the windows (Algorithm S3). For $N > 1{,}500$ the core step is never run on the whole vector.

##### *The core step.*

Algorithm S1 describes the optimisation loop for a tree encoded by a vector on $n$ leaves and an $n \times n$ distance matrix. For the full tree, $n = N$, whereas for a condensed window, $n = K$ and the condensed distance matrix is used.

##### *Extension to large trees: forming a window.*

The full tree is stored as rooted child arrays, and each window is identified by a root vertex. The finest pass cuts the internal vertices of the tree into connected pieces of at most about 1,050 vertices, each piece with its leaves being one window; coarser passes take rooted subtrees spanning at most $c$ leaves, and the backbone window spans the entire tree. Components are selected as in Algorithm S2 (line 1), so a window of the fine tiling resolves the leaves of its piece individually, while a backbone window of millions of leaves is condensed to at most $K$ large clades. The skeleton is encoded as an ordered Phylo2Vec vector of length $K-1$, with a permutation to its components, optimised with Algorithm S1 against the capped matrix $\widehat{D}$ built on the GPU, and written back over the same internal vertices, with every component reattached unchanged. A window that spans the whole tree is first re-rooted on the edge that divides its leaves most evenly, which keeps the windows of later passes balanced. Every window, from about $10^3$ leaves to a whole tree of $10^7$, thus reaches the GPU in the same form: a vector of length $K-1$, a $K \times P$ table of representatives and $O(K^2)$ working arrays.

##### *Schedule and stopping.*

Windows at the same scale with no ancestor–descendant relationship form a wave. The windows of a wave are solved independently, each against the tree as it stood at the start of the wave, each writes back only its own subtree, and the gains are summed

**Algorithm S1** Optimise: the core step. For a tree of at most 1,500 leaves, $v$ encodes the whole tree and $D$ is the distance matrix; for a window, $v$ is the window's vector and $D$ its condensed matrix (Algorithm S2).

---

**Input:** an ordered Phylo2Vec vector $v$ with its map $\pi$ to the original leaves or components, a distance matrix $D$ between them, iteration budget $I$, batch cap $B$ (128 at the start).

**Output:** the best tree $G_\star$ found.

1 $G \leftarrow \mathsf{Decode}(v)$; $G_\star \leftarrow G$; $G_{\mathrm{prev}} \leftarrow G$  *$G_{\mathrm{prev}}$: the tree before the last batch*

2 **for** $t = 1, \ldots, I$ **do**

3   relabel $G$ to an ordered vector $v$, changing between the labelling and its reverse at every second sweep (CPU); balanced-average table and best move per row of $\Delta$ in $O(n^2)$ for $n$ leaves on the GPU (Proposition S1.1); $L \leftarrow L(G; D)$

4   **if** sweep $t - 1$ applied a batch and $L \geq L(G_{\mathrm{prev}}; D)$ **then** $G \leftarrow G_{\mathrm{prev}}$; **if** $B = 1$ **then break**; $B \leftarrow \max(1, B/2)$; **continue** *objective did not fall: restore the tree, use smaller batches*

5   **if** sweep $t - 1$ applied a batch **then** $B \leftarrow \min(128, B + 16)$  *objective fell: allow larger batches*

6   **if** $L < L(G_\star; D)$ **then** $G_\star \leftarrow G$

7   $R \leftarrow$ rows of $v$ with a negative best move, ordered by improvement

8   **if** $R = \varnothing$ and the other labelling has not been tried since the last batch **then** reverse the labelling; **continue**  *each labelling sees a different SPR neighbourhood, Section S3*

9   **if** $R = \varnothing$ **then break**  *nothing improves under either labelling*

10   $G_{\mathrm{prev}} \leftarrow G$; apply to $G$ the first moves of $R$ whose prune and regraft paths are node-disjoint, at most $B$ of them

11 **return** $G_\star$

---

**Algorithm S2** Window: forming a window of the current tree, solving it, and writing the result back. Every window at every scale is one call of this routine, with $K \leq 1{,}500$ and $P = 64$ in all analyses.

---

**Input:** the current tree $T$ (rooted child arrays, decoded once from the start vector), a window root $r$, component cap $K$, cap on representatives $P$.

**Output:** $T$ with the window rearranged if its skeleton improved.

1 $\mathcal{S} \leftarrow \mathsf{SelectClades}(T, r, K)$: split the largest subtree below $r$ into its two children, repeatedly, until the component limit is reached or only single leaves remain (a window of the fine tiling also stops at the pieces below it). The unsplit subtrees and the part of $T$ outside the window are the components $S_1, \ldots, S_K$  *Section S2*

2 $(v_{\mathrm{box}}, \pi, G_0) \leftarrow \mathsf{Condense}(T, \mathcal{S})$: the splits form the skeleton $G_0$, a rooted tree on the $K$ components; Encode and Relabel turn it into an ordered Phylo2Vec vector $v_{\mathrm{box}}$ of length $K - 1$ and a map $\pi$ from its entries to components  *Section S1*

3 $\widehat{D} \leftarrow \mathsf{CondensedMatrix}(\mathsf{Represent}(S_1, P), \ldots, \mathsf{Represent}(S_K, P))$  *Lemma S3.1, Equation* (S3)

4 $G_\star \leftarrow \mathsf{Optimise}(v_{\mathrm{box}}, \pi, \widehat{D})$  *Algorithm S1*

5 **if** $L(G_\star; \widehat{D}) < L(G_0; \widehat{D})$ **then** $T \leftarrow \mathsf{Expand}(T, r, G_\star, \pi)$: decode $G_\star$, write it over the internal vertices of the window, and reattach every component unchanged at its leaf. If the window is all of $T$, first re-root $G_\star$ on the edge that divides its leaves most evenly  *Proposition S3.4*

6 **return** $T$

---

in a fixed order, so the tree does not depend on how many GPUs share the wave. Algorithm S3 gives the complete schedule.

A window stops when no row of $\Delta$ yields an improving move under either labelling (a predicted improvement below $10^{-6}$ in tree length counts as none) or after $I = 200$ iterations. A round is one pass through lines 4–8 of Algorithm S3. With $g_r$ the total decrease from accepted windows in round $r$ and $g$ the cumulative decrease, both under the capped objective rather than rescored on the full tree, the search stops after the first round $r \geq 1$ with $g_r \leq \tau g$, or after $R$ rounds, and a final pass through the local tiling follows. Most searches on simulated data stopped after two to six rounds and a few ran seven or all eight; every SILVA search and the search on the SARS-CoV-2 genomes ran all eight. Repeating the RNASim, Jukes–Cantor and random-tree searches at $10^5$, $10^6$ and $10^7$ sequences on the same datasets and starting-tree samples (one run per series at $10^7$), two rounds took 20–40% less time than the full search and left the number of incorrect splits within 0.2% of it, except on the Jukes–Cantor alignment of $10^7$ sequences (2% more). One round took 32–67% less time, gave the same error on random trees and up to 1.5% more incorrect splits on the RNASim and Jukes–Cantor alignments of up to $10^6$ sequences, and at $10^7$ sequences 5% more for RNASim and twice as many for Jukes–Cantor.

**Algorithm S3** The multi-scale V-cycle, one run of VecME. The leaf span $c$ sets how many leaves a window covers before Window (Algorithm S2) condenses it to at most $K$ components. All analyses use $R = 8$ and $\tau = 10^{-6}$.

**Input:** packed alignment, start tree $T$ from sample-and-place, rounds $R$, tolerance $\tau$.
**Output:** tree $T$ with branch lengths.

```
1   g ← 0                                        cumulative decrease of the capped objective
2   for round r = 0, ..., R − 1 do
3     g_r ← 0
4     if r ≥ 1 and N ≥ 5,000 then Window(root of T)                          global backbone
5     Waves(1,050)                                                      fine tiling, Fig. 1f
6     if r ≥ 1 and N ≥ 5,000 then Window(root of T)
7     for leaf span c in 4,096, 16,384, ... < N;  N;  N/4, N/16, ... > 3,200;  3,200
      do                                                                      the V, Fig. 1f
8       Waves(c)                             each c-leaf region condensed to a K ≤ 1,500 box
9     g_r ← decrease of the objective in this round; g ← g + g_r
10    if r ≥ 1 and g_r ≤ τg then break
11  Waves(1,050)                                               final fine cleanup, N > 1,050
12  estimate branch lengths; return T
```

Waves($c$) applies Window to every window of scale $c$, one wave after another. For $c = 1{,}050$ the windows are the pieces of the fine tiling. For larger $c$ they are the maximal rooted subtrees of $T$ spanning at most $c$ leaves and more than $c/4$ (more than 1,050 when $c \leq 4{,}096$).

##### ***Branch lengths.***

Once the topology is fixed, each edge length follows from the balanced minimum-evolution formulas used in FastME [1, 7], as a linear combination of the balanced distances among the two child subtrees $A_p, B_p$ and the rest of the tree $O_p$ at its endpoints. Only the three distances $(A_p, B_p)$, $(A_p, O_p)$ and $(B_p, O_p)$ at each of the

$N - 2$ internal vertices are needed. Every internal vertex is given representatives of the subtree below it in one bottom-up pass and of the rest of the tree in one top-down pass; at each step the representatives of two subtrees are merged with halved weights, the 64 heaviest leaves are kept and their weights renormalised to one, a simpler rule than Lemma S3.1. Each of the $3(N - 2)$ distances then takes at most $64^2$ sequence comparisons, so branch lengths and the tree length cost $O(N)$ rather than $O(N^2)$ work.

##### ***Sequences and distances.***

Each GPU stores the alignment and computes distances as needed during tree search. We used Jukes–Cantor distances for the simulations [10]. For SILVA, we adapted the eigenvalue approach of Penn et al. [11] to fit one $\mathrm{GTR} + \Gamma$ model per alignment and estimate individual distances by symmetric weighted least squares (SymWLS).

To fit the model, we sampled 100,000 sequence pairs and retained those with at least 30 shared unambiguous sites. Let $C_{ij}^{ab}$ count sites at which sequences $a$ and $b$ carry bases $i$ and $j$, and let $p_{ij}(d; S, \alpha, \pi)$ be their joint probability at distance $d$ under the unit-rate $\mathrm{GTR}+\Gamma$ model [11]. We estimated base frequencies $\pi$ from pooled counts and fitted the exchangeabilities $S$ and rate shape $\alpha$ by penalised composite likelihood, allowing each retained pair its own distance:

$$(\widehat{S}, \widehat{\alpha}) = \underset{S,\alpha}{\arg\max} \left\{ \sum_{(a,b)} \left[ \max_{10^{-7} \le d \le 10} \sum_{i,j} C_{ij}^{ab} \log p_{ij}(d; S, \alpha, \pi) \right] - \frac{1}{\alpha} \right\}. \tag{S6}$$

The penalty discourages strong rate variation when the data provide little information about $\alpha$. Bootstrap replicates reused the full-alignment fit.

During tree search, SymWLS combines three spectral estimates of the distance between each pair. Let $F$ be its normalised count table after adding $10^{-5}$ to each cell count, with row and column frequencies $f$ and $g$. Let $\sigma_k$ be the three non-trivial singular values of the matrix with entries $(F_{ij} - f_i g_j)/\sqrt{f_i g_j}$, in decreasing order. Let $r_k$ be the magnitudes of the three non-zero eigenvalues of the unit-rate GTR generator, in increasing order, using $\widehat{S}$ and pair-specific base frequencies $\xi_i \propto \sqrt{f_i g_i}$. Under the model, $h_\alpha(\sigma_k) = \alpha(\sigma_k^{-1/\alpha} - 1) \approx r_k d$, so all three modes estimate the same distance. We fit their common slope:

$$\widehat{d}_{ab} = \frac{\sum_{k=1}^{3} w_k r_k \, h_{\widehat{\alpha}}(\sigma_k)}{\sum_{k=1}^{3} w_k r_k^2}, \qquad w_k = \frac{z_k^{2+2/\widehat{\alpha}}}{1 - z_k^2 + 10^{-4}}. \tag{S7}$$

These weights downweight saturated modes. We initialise $z_k = \sigma_k$ and update the weights twice using the fitted values $z_k = (1 + r_k \widehat{d}_{ab}/\widehat{\alpha})^{-\widehat{\alpha}}$. Thus only the initial model fit requires numerical optimisation over pair distances. Table S2 reports parameter recovery in simulations.

##### ***Trees and relabelling.***

The current tree is held on the CPU as rooted child arrays. Decoding a Phylo2Vec vector into this form and encoding a tree back into an ordered vector are both $O(N)$

operations. The ordered labelling follows a single simple rule: at every internal vertex, the child whose subtree contains the smallest current leaf label keeps the parent's label and the other child receives the next unused label. The reversed labelling swaps the two roles. Leaf identities travel with the permutation ordering $\pi$.

##### ***Initialisation.***

Sample-and-place uses only the sequences. A random subsample of $n_0$ leaves is given a tree by the same solver, started in the same way from a subsample a tenth the size, down to 1,000 leaves. The smallest subsample starts from a random tree. Every other sequence is assigned on the GPU to its nearest sampled sequence by $p$-distance over shared valid sites (which orders pairs exactly as the Jukes–Cantor distance does; the same assignment is used when the optimiser's distance is GTR+$\Gamma$), and each sampled leaf is then replaced by a small balanced tree of itself and its assigned sequences, paired level by level in random order.

### S5 Supporting results

##### ***Simulated data.***

For RNASim and JC, each replicate with $N \leq 10^5$ leaves uses a random subset of $N$ leaves of the PASTA reference tree [12] and the tree induced on them. RNASim alignments are the benchmark's own sequences for these leaves (1,596 sites, with gaps). JC alignments are simulated on the same trees under the Jukes–Cantor model [10], without rate variation across sites, with 10,000 sites (1,000 for the shorter alignments), and branch lengths scaled by a constant factor (median pairwise distance about 0.36 substitutions per site at $10^5$ leaves [13]). The $10^6$- and $10^7$-leaf alignments expand the $10^5$-leaf data: each leaf becomes a ten-leaf clade of fixed shape, once for $10^6$ and twice for $10^7$, and on each branch of a new clade every site is redrawn uniformly from the four bases with probability $2^{-7}$, which adds shallow structure without adding signal on the inherited backbone splits. The random trees are pure-birth (Yule) trees with one birth rate at every size, set so that a tree of one million lineages has an expected root height of 0.2 substitutions per site. Table S4 gives the time and error of VecME at every size, and Figs. S1–S3 the runtime, error and memory of every program.

Table S3 compares VecME with FastME on the same distance matrices. Started from FastME's converged tree, VecME left the tree unchanged in 458 of 475 replicates, shortened it in 12 (by at most 1.8 ppm) and changed its length by under 0.1 ppm in the remaining five.

Table S6 reports bootstrap support and agreement among repeated searches for the branches of the tree inferred from the full alignment. On the simulated pandemic, the CMAPLE tree and the true tree differ from that tree at 11.8% and 12.1% of its splits, against 16.7–17.8% for the 64 bootstrap trees and 7.7–7.8% for the eight repeated searches. Almost all of the splits absent from the true tree (98%) are on branches shorter than half a substitution, of which 36% are in the true tree, against at least 98.6% of longer branches. Of the 82,826 branches to which CMAPLE assigns positive length, 82,726 are in the tree and each of the remaining 100 occurs in at least one bootstrap tree.

##### ***Sensitivity to the cap on representatives.***

At $10^4$ and $10^5$ sequences, the RF distance from each tree to the $P = 64$ tree of the same alignment and seed was on average at most two-thirds of that between $P = 64$ trees from different seeds, and at $10^6$ sequences the two were comparable. All tree lengths were within 0.004% of the $P = 64$ length (Table S1).

##### ***Bootstrap calibration on independent lineages.***

In the reference tree of the one-million-leaf random-tree simulation, 1.78% of splits are absent from the true tree. Fewer large clades than small ones had support of at least 95% (85% of clades of $10^4$–$10^5$ leaves against 93% of clades of at most ten). Splits of mean support 44, 75 and 92% were correct in 46, 79 and 96% of cases (Fig. S4), and 96.5% of the incorrect splits were found by all eight repeated searches, so the variation among bootstrap trees mainly reflects the resampling of alignment columns rather than the search.

##### ***Historical SARS-CoV-2 genomes.***

The tree of the genomes was compared, by matching splits, with the maximum-likelihood tree of the same genomes inferred with MAPLE [14] (v0.6.11), which carries a Pango lineage label for each genome, leaving out branches shorter than half a substitution (0.5/29,903 substitutions per site).

Estimated branch lengths were below half a substitution for 79% of branches in the VecME tree and 78% in the MAPLE tree, including 1,605,004 MAPLE branches of length zero. Of these short VecME branches, 5% matched a MAPLE split, with a mean bootstrap proportion of 6%. For the remaining branches (Table S11), bootstrap proportions separated those shared with MAPLE from the others with an AUC of 0.90, and the eight repeated searches recovered 89% of them. For the 136 of these branches with more than 10,000 genomes on the smaller side, exact agreement with MAPLE was 7% and transfer agreement 95%. Of the MAPLE branches of at least half a substitution, 95.7% occurred in at least one of the 100 bootstrap trees.

The Alpha, Delta and Omicron clades differed from their MAPLE counterparts by five or six genomes and had transfer support above 99.99% but bootstrap proportions of only 4–38% (Table S12), as one genome crossing a clade boundary breaks the identical split: for Alpha, 22 of its 289,119 genomes changed clade membership per replicate on average. Sublineages within Delta and Omicron rested on one substitution or none in both trees and had low bootstrap proportions. Of the 144 Pango lineages with at least 1,000 genomes, a branch misplacing at most 1% of the lineage existed for 100 in the VecME tree and 97 in the MAPLE tree.

For local resolution (Fig. 3c), the counts include the focal genome, 1.5% of genomes lacked a complete sampling date, and 34 months, from March 2020 to December 2022, had at least 5,000 dated genomes. The 70% threshold is in common use for bootstrap support [15], and 95.5% of the 229,185 branches meeting it and the length criterion had an identical split in the MAPLE tree. The monthly median count was below 100 in 21 of the 34 months. It rose to 1,402 in June 2021, as Delta replaced earlier lineages, and to 42,211 and 40,637 in January and February 2022, as Omicron emerged (42% and 43% of the genomes sampled in the corresponding 31-day windows), and fell below 100 again in August 2021 and September 2022. Higher support thresholds increased the counts (Table S13): at 90%, the median was never below 100 and exceeded one-third of contemporaneous genomes in 18 months.

##### ***SILVA Release 144.***

SILVA files 73,280 chloroplast and 37,084 mitochondrial sequences under Bacteria. Of these, 24,108 and 23,417 were placed within the Eukaryota clade of the tree, together 47,525 of the 47,547 bacteria-labelled sequences in that clade (Fig. 4d).

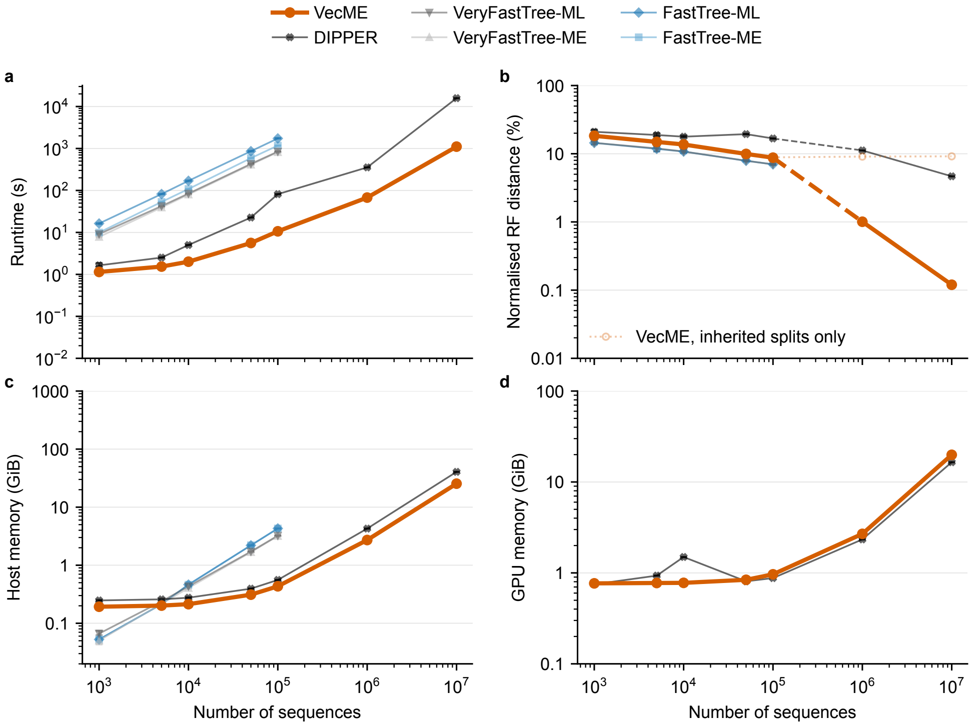


**Fig. S1 Scaling on RNASim alignments (1,596 sites).** (**a**) Runtime, (**b**) normalized Robinson–Foulds (RF) distance, (**c**) host memory, (**d**) GPU memory against the number of sequences. Points give the mean over five replicates and whiskers their range. In **b**, the dotted line with open symbols gives VecME's error on the inherited splits alone: the splits of the 100,000-sequence tree whose sequences the $10^6$- and $10^7$-sequence alignments expand into clades, starting from the error on that alignment at $10^5$ sequences.

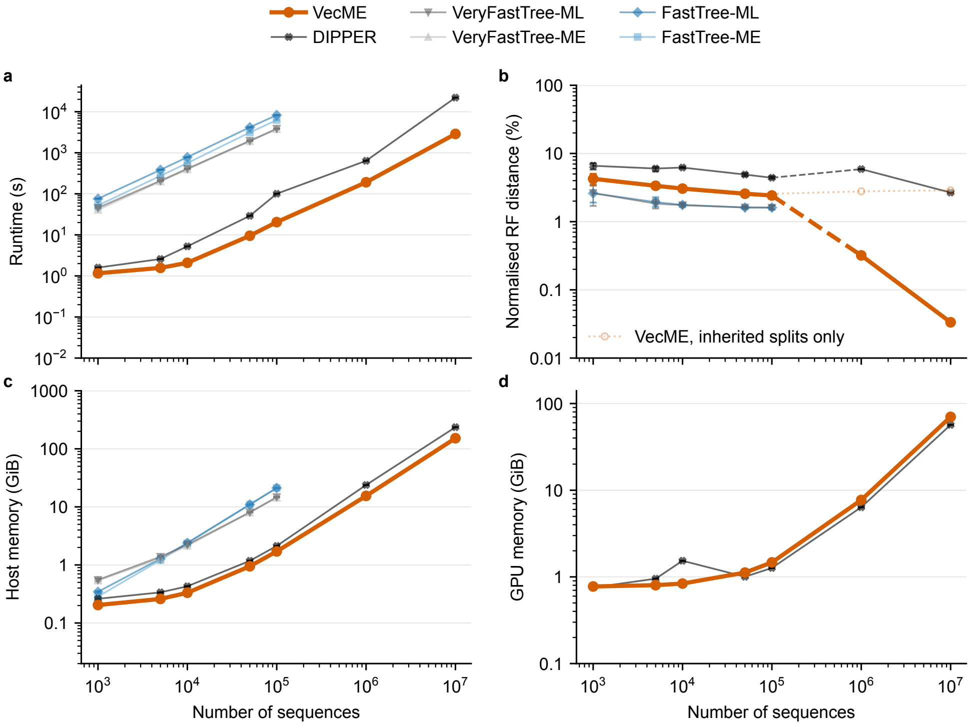



**Fig. S2 Scaling on Jukes–Cantor alignments (10,000 sites).** As Supplementary Fig. S1, for Jukes–Cantor alignments simulated on the same trees, with the $10^6$- and $10^7$-sequence alignments again built by expansion.

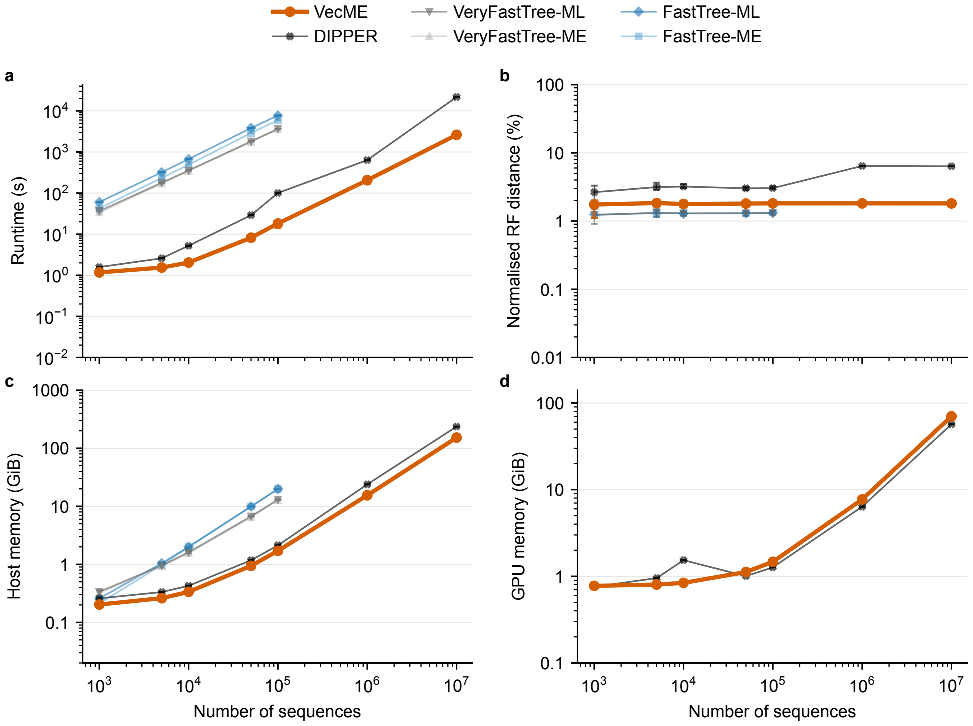



**Fig. S3 Scaling on random-tree Jukes–Cantor alignments (10,000 sites).** As Supplementary Fig. S1, for Jukes–Cantor alignments simulated on random (Yule) trees at every size.

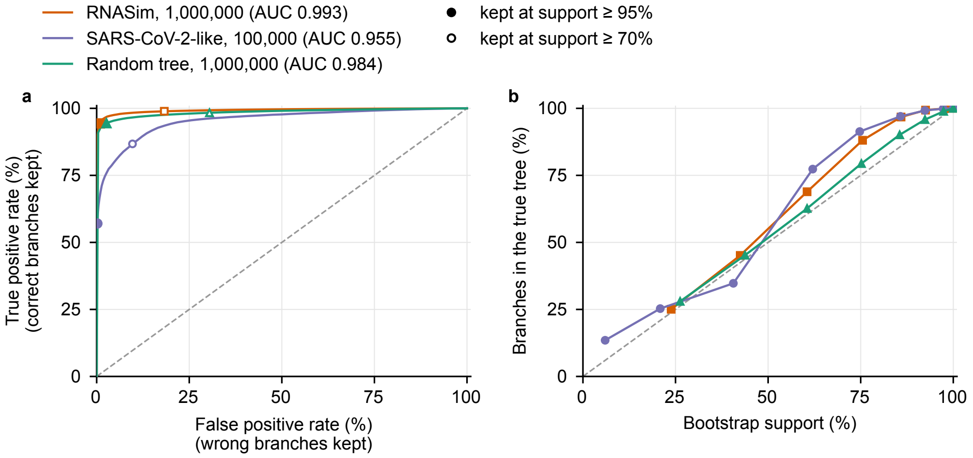


**Fig. S4 Bootstrap support against the true tree.** Exact bootstrap support from 64 replicates of the VecME trees of three simulations: RNASim ($10^6$ sequences), a simulated pandemic of the CMAPLE benchmark ($10^5$ sequences, mean branch length $10^{-4}$ substitutions per site; SARS-CoV-2-like) and Jukes–Cantor alignments on a random tree ($10^6$ sequences). (**a**) Receiver operating characteristic: the share of correct branches (splits in the true tree) kept against the share of wrong branches kept, as the support threshold falls; filled and open symbols mark thresholds of 95% and 70%, and the key gives the area under the curve (AUC). (**b**) Share of branches in the true tree against mean support, per support bin, omitting bins with fewer than 50 branches. Above the dashed diagonal, support underestimates the share of correct branches; below it, support overestimates it.

**Table S1 Sensitivity to the cap on representatives.** Each run uses the recorded configuration (sample-and-place start, eight rounds, tolerance stop) with only the cap $P$ changed; $P = 64$ is the recorded setting and the reference row. Five replicates (mean ± s.d.) at $10^4$ and $10^5$ leaves, one at $10^6$. $\Delta L$: BME length of the output tree minus that of the $P = 64$ tree from the same replicate, both scored by the independent evaluator: exactly at $10^4$ leaves, and under a common cap of 1,024 representatives at $10^5$ and $10^6$ leaves, where exact scoring exceeds host memory. RF versus $P = 64$ is the Robinson–Foulds distance between the two trees from the same seed. One B200 GPU per run.

| Dataset | $N$ | $P$ | RF to truth (%) | $\Delta L$ vs $P$=64 | RF vs $P$=64 (%) |
| --- | --- | ---: | ---: | ---: | ---: |
| RNASim | 10,000 | 16 | 13.670 ± 0.426 | 0.003 ± 0.003 | 0.308 ± 0.128 |
| RNASim | 10,000 | 32 | 13.680 ± 0.444 | 0.002 ± 0.002 | 0.238 ± 0.106 |
| RNASim | 10,000 | 64 | 13.666 ± 0.431 | ref. | ref. |
| RNASim | 10,000 | 128 | 13.662 ± 0.435 | 0.001 ± 0.001 | 0.170 ± 0.112 |
| RNASim | 10,000 | 256 | 13.654 ± 0.440 | 0.000 ± 0.001 | 0.216 ± 0.075 |
| RNASim | 100,000 | 16 | 8.761 ± 0.066 | −0.008 ± 0.052 | 0.293 ± 0.034 |
| RNASim | 100,000 | 32 | 8.756 ± 0.064 | 0.011 ± 0.021 | 0.255 ± 0.057 |
| RNASim | 100,000 | 64 | 8.755 ± 0.067 | ref. | ref. |
| RNASim | 100,000 | 128 | 8.756 ± 0.066 | 0.049 ± 0.044 | 0.246 ± 0.031 |
| RNASim | 100,000 | 256 | 8.759 ± 0.067 | −0.001 ± 0.058 | 0.245 ± 0.032 |
| RNASim | 1,000,000 | 16 | 1.008 | −0.003 | 0.049 |
| RNASim | 1,000,000 | 32 | 1.008 | −0.010 | 0.035 |
| RNASim | 1,000,000 | 64 | 1.005 | ref. | ref. |
| RNASim | 1,000,000 | 128 | 1.007 | −0.032 | 0.030 |
| RNASim | 1,000,000 | 256 | 1.006 | −0.036 | 0.027 |
| JC | 10,000 | 16 | 3.059 ± 0.108 | 0.000 ± 0.000 | 0.016 ± 0.015 |
| JC | 10,000 | 32 | 3.057 ± 0.110 | 0.000 ± 0.000 | 0.004 ± 0.005 |
| JC | 10,000 | 64 | 3.053 ± 0.109 | ref. | ref. |
| JC | 10,000 | 128 | 3.053 ± 0.109 | 0.000 ± 0.000 | 0.008 ± 0.018 |
| JC | 10,000 | 256 | 3.057 ± 0.111 | 0.000 ± 0.000 | 0.008 ± 0.013 |
| JC | 100,000 | 16 | 2.418 ± 0.132 | 0.017 ± 0.012 | 0.024 ± 0.004 |
| JC | 100,000 | 32 | 2.420 ± 0.131 | 0.004 ± 0.017 | 0.014 ± 0.005 |
| JC | 100,000 | 64 | 2.419 ± 0.133 | ref. | ref. |
| JC | 100,000 | 128 | 2.419 ± 0.134 | −0.011 ± 0.042 | 0.006 ± 0.004 |
| JC | 100,000 | 256 | 2.420 ± 0.134 | −0.001 ± 0.014 | 0.008 ± 0.004 |
| JC | 1,000,000 | 16 | 0.321 | 0.000 | 0.009 |
| JC | 1,000,000 | 32 | 0.320 | −0.019 | 0.006 |
| JC | 1,000,000 | 64 | 0.320 | ref. | ref. |
| JC | 1,000,000 | 128 | 0.320 | 0.001 | 0.003 |
| JC | 1,000,000 | 256 | 0.320 | −0.009 | 0.004 |

**Table S2  Recovery of the** $\mathrm{GTR}+\Gamma$ **parameters.** Alignments of 1,000 sequences were simulated on a random tree with exchangeabilities 0.5, 2.0, 0.5, 0.5, 2.0, 0.5 (AC, AG, AT, CG, CT, GT), base frequencies 0.30, 0.20, 0.27, 0.23 and Gamma-distributed rates across sites, at a median $p$-distance of 0.10 or 0.45, and fitted from 100,000 random sequence pairs. The fitted shape $\hat{\alpha}$ is given as the median and range over 5 replicate alignments; values above 100 mean that no rate variation was detected. Rate error is the root-mean-square error of the six log exchangeabilities (0.1 is about 10%), averaged over replicates.

| True $\alpha$ | Sites | Median $p$ | $\hat{\alpha}$, median (range) | Rate error |
|---:|---:|---:|:---|---:|
| 0.5 | 1,000 | 0.10 | 0.40 (0.08–>100) | 0.183 |
| 0.5 | 1,000 | 0.45 | 0.49 (0.41–0.70) | 0.156 |
| 0.5 | 5,000 | 0.10 | 0.37 (0.24–0.65) | 0.061 |
| 0.5 | 5,000 | 0.45 | 0.47 (0.45–0.56) | 0.059 |
| 0.5 | 50,000 | 0.10 | 0.49 (0.42–0.54) | 0.016 |
| 0.5 | 50,000 | 0.45 | 0.51 (0.48–0.51) | 0.018 |
| 2 | 1,000 | 0.10 | >100 (0.27–>100) | 0.139 |
| 2 | 1,000 | 0.45 | 1.60 (1.53–3.73) | 0.081 |
| 2 | 5,000 | 0.10 | >100 (0.62–>100) | 0.057 |
| 2 | 5,000 | 0.45 | 2.38 (1.88–2.49) | 0.033 |
| 2 | 50,000 | 0.10 | 4.02 (2.52–>100) | 0.018 |
| 2 | 50,000 | 0.45 | 1.89 (1.83–2.24) | 0.010 |

**Table S3 Comparison of VecME and FastME on the same distance matrices.** $N$: number of sequences. Times are whole runs, from reading the input to writing the tree (FastME: all its runs, one CPU thread), averaged over the replicates of each program (denominator in “Wins/ties”). Wins/ties: replicates in which the VecME tree is at least as short as FastME’s. $\Delta$: relative difference in length (VecME − FastME)/FastME. SPR gain: relative shortening of the VecME tree by FastME’s SPR search, rerun until the tree stopped changing. $\Delta$ and SPR gain are shown as mean ± s.d. over the replicates. Subsets are random draws from the $10^6$-sequence alignments. **a**: Each program started from its own initial tree (FastME: BIONJ, then NNI and SPR, rerun until the tree stopped changing; VecME: sample-and-place). **b**: Both programs started from the same random tree.

| | | Time (s) | | | BME length VecME vs FastME | | SPR gain |
| --- | --- | --- | --- | --- | --- | --- | --- |
| Dataset | $N$ | FastME (CPU) | VecME (A6000) | VecME (B200) | Wins/ties | $\Delta$ ($\times 10^{-6}$) | ($\times 10^{-6}$) |
| **a** | | | | | | | |
| JC | 1,000 | 7.6 | 0.25 | 0.79 | 2/5 | 0.09 ± 0.49 | 0.00 ± 0.00 |
| JC | 2,000 | 74.0 | 0.32 | 0.83 | 3/5 | 0.00 ± 0.00 | 0.00 ± 0.00 |
| JC | 5,000 | 1,446.6 | 0.56 | 1.13 | 2/5 | 0.16 ± 0.38 | 0.01 ± 0.01 |
| JC | 10,000 | 16,092.6 | 1.10 | 1.38 | 2/5 | 0.00 ± 0.12 | 0.02 ± 0.05 |
| JC subsets | 1,000 | 18.2 | 0.26 | 0.84 | 67/100 | 0.12 ± 1.07 | 0.02 ± 0.18 |
| JC subsets | 2,000 | 88.4 | 0.33 | 0.94 | 48/100 | 0.11 ± 0.58 | 0.01 ± 0.06 |
| JC subsets | 5,000 | 1,674.0 | 0.63 | 1.22 | 10/20 | 0.07 ± 0.22 | 0.07 ± 0.17 |
| RNASim | 1,000 | 17.1 | 0.26 | 0.70 | 1/5 | 17.05 ± 17.27 | 0.00 ± 0.00 |
| RNASim | 2,000 | 163.8 | 0.35 | 0.74 | 1/5 | 5.14 ± 5.07 | 0.24 ± 0.40 |
| RNASim | 5,000 | 3,159.9 | 0.65 | 1.00 | 0/5 | 7.25 ± 7.88 | 5.48 ± 5.62 |
| RNASim subsets | 1,000 | 27.2 | 0.26 | 0.85 | 46/100 | 3.87 ± 18.47 | 0.72 ± 2.78 |
| RNASim subsets | 2,000 | 176.4 | 0.36 | 0.77 | 42/100 | 1.95 ± 10.87 | 1.28 ± 4.27 |
| RNASim subsets | 5,000 | 3,260.9 | 0.74 | 1.06 | 10/20 | 0.53 ± 6.23 | 1.25 ± 1.67 |
| **b** | | | | | | | |
| JC | 1,000 | 207.8 | 0.45 | 0.92 | 2/5 | 0.33 ± 0.53 | 0.00 ± 0.00 |
| JC | 2,000 | 2,847.2 | 0.83 | 1.25 | 4/5 | 0.00 ± 0.00 | 0.00 ± 0.00 |
| JC | 5,000 | 58,366.8 | 1.92 | 2.14 | 0/5 | 0.02 ± 0.02 | 0.01 ± 0.01 |
| JC subsets | 1,000 | 294.5 | 0.46 | 0.98 | 75/100 | 0.23 ± 1.77 | 0.02 ± 0.17 |
| JC subsets | 2,000 | 2,941.7 | 0.85 | 1.31 | 43/100 | 0.18 ± 0.37 | 0.06 ± 0.22 |
| JC subsets | 5,000 | 58,449.8 | 2.12 | 2.22 | 14/20 | −0.05 ± 0.13 | 0.00 ± 0.00 |
| RNASim | 1,000 | 285.5 | 0.48 | 0.84 | 2/5 | 4.00 ± 10.32 | 3.28 ± 5.30 |
| RNASim | 2,000 | 3,084.7 | 0.98 | 1.18 | 1/5 | 13.08 ± 23.10 | 12.78 ± 20.53 |
| RNASim | 5,000 | 59,913.5 | 2.41 | 2.20 | 4/5 | −1.61 ± 5.51 | 0.80 ± 1.45 |
| RNASim subsets | 1,000 | 308.1 | 0.49 | 1.03 | 46/100 | 0.79 ± 17.71 | 1.42 ± 4.95 |
| RNASim subsets | 2,000 | 3,064.2 | 1.01 | 1.21 | 55/100 | −0.92 ± 10.12 | 0.72 ± 1.62 |
| RNASim subsets | 5,000 | 60,149.0 | 2.55 | 2.28 | 9/20 | 3.10 ± 17.84 | 5.09 ± 14.74 |

**Table S4 Simulation accuracy and timed inference.** Times shown include initialisation, refinement and branch estimation, excluding input conversion/loading and diagnostic evaluation. Values are mean ± s.d. where replicates were performed. $R$: number of runs. All entries use one B200 GPU and 12 CPU threads. Trees of $10^6$ and $10^7$ leaves expand a 100,000-leaf reference tree, so most of their splits lie in the added clades and their overall RF is not comparable with that at smaller sizes. Backbone is the RF error on the splits of the 100,000-leaf tree alone, given at 100,000 leaves for the one alignment that was expanded. At $10^6$ and at $10^7$ leaves the five runs use five starting-tree samples on one alignment. RF and backbone errors are percentages.

| Data | Leaves | $R$ | Time (s) | RF (%) | Backbone (%) |
| --- | ---: | ---: | ---: | ---: | ---: |
| RNASim | 1,000 | 5 | 0.046 ± 0.006 | 18.31 ± 1.27 | — |
| RNASim | 5,000 | 5 | 0.410 ± 0.032 | 14.91 ± 0.60 | — |
| RNASim | 10,000 | 5 | 0.856 ± 0.053 | 13.67 ± 0.43 | — |
| RNASim | 50,000 | 5 | 4.23 ± 0.48 | 9.93 ± 0.12 | — |
| RNASim | 100,000 | 5 | 8.96 ± 0.84 | 8.75 ± 0.07 | 8.86 |
| RNASim | 1,000,000 | 5 | 61.06 ± 5.53 | 1.01 ± 0.00 | 9.08 |
| RNASim | 10,000,000 | 5 | 1,054.50 ± 69.32 | 0.12 ± 0.00 | 9.17 |
| JC | 1,000 | 5 | 0.036 ± 0.005 | 4.25 ± 0.69 | — |
| JC | 5,000 | 5 | 0.322 ± 0.008 | 3.36 ± 0.18 | — |
| JC | 10,000 | 5 | 0.705 ± 0.022 | 3.05 ± 0.11 | — |
| JC | 50,000 | 5 | 6.75 ± 0.95 | 2.57 ± 0.12 | — |
| JC | 100,000 | 5 | 16.04 ± 2.31 | 2.42 ± 0.13 | 2.56 |
| JC | 1,000,000 | 5 | 159.26 ± 2.09 | 0.32 ± 0.00 | 2.78 |
| JC | 10,000,000 | 5 | 2,553.40 ± 11.82 | 0.03 ± 0.00 | 2.88 |

**Table S5 VecME, CMAPLE and MAPLE on the simulated pandemic alignments.** Branch length: mean, in $10^{-5}$ substitutions per site. $N$: number of sequences. One run per program and alignment; normalised RF distance against the true tree. VecME: version 0.1.0 on one RTX A6000 GPU, from reading the input to writing the tree. CMAPLE: version 2.0.0 on 12 CPU threads, the whole run. MAPLE: trees and times archived with the benchmark [16].

| | | Time (s) | | | Normalised RF distance (%) | | |
| ---: | ---: | ---: | ---: | ---: | ---: | ---: | ---: |
| Branch length | $N$ | VecME | CMAPLE | MAPLE | VecME | CMAPLE | MAPLE |
| 5 | 100,000 | 44.3 | 598.4 | 4,169.0 | 24.90 | 24.29 | 24.32 |
| | 200,000 | 95.1 | 2,396.5 | 10,886.0 | 24.79 | 24.39 | 24.42 |
| | 500,000 | 298.4 | 15,443.7 | 25,653.0 | 24.42 | 23.96 | 23.95 |
| 10 | 100,000 | 46.7 | 740.0 | 5,543.0 | 12.14 | 11.90 | 11.91 |
| | 200,000 | 84.2 | 2,925.2 | 7,954.0 | 11.86 | 11.66 | 11.67 |
| | 500,000 | 395.0 | 19,071.7 | 23,771.0 | 11.80 | 11.68 | 11.68 |
| 15 | 100,000 | 48.6 | 1,011.7 | 8,781.0 | 7.29 | 7.25 | 7.27 |
| | 200,000 | 103.2 | 4,069.2 | 23,829.0 | 7.32 | 7.17 | 7.17 |
| | 500,000 | 332.0 | 21,544.7 | 51,608.0 | 7.16 | 7.11 | 7.12 |

**Table S6 Bootstrap support and search reproducibility.** Means over the branches of the tree inferred from the full alignment, in percent. $N$: number of sequences. Bootstrap: 64 trees from resampled alignment columns. Repeated searches: 8 searches of the unchanged alignment with different seeds. True tree: the same measures against the true tree. TBE: transfer bootstrap expectation; exact: share of trees with the identical split. Pandemic: 30,000 sites, mean branch length $10^{-4}$ substitutions per site; branches of at least half a substitution ($\geq 1$ SNP, 81.9%) and of near-zero length ($\approx 0$ SNPs, $< 1.5 \times 10^{-5}$, 18.1%), which hold 96.0% of the false splits.

| | | Bootstrap | | Repeated searches | | True tree | |
|---|---:|---:|---:|---:|---:|---:|---:|
| Data | $N$ | TBE | Exact | TBE | Exact | Transfer | Exact |
| RNASim | 100,000 | 95.67 | 89.66 | 99.84 | 99.49 | 96.30 | 91.13 |
| RNASim | 1,000,000 | 99.18 | 98.19 | 99.99 | 99.95 | 99.71 | 98.99 |
| Random tree | 1,000,000 | 99.03 | 97.95 | 99.97 | 99.96 | 99.16 | 98.22 |
| Pandemic, all branches | 100,000 | 90.63 | 82.66 | 95.81 | 92.25 | 94.12 | 87.90 |
| Pandemic, $\geq 1$ SNP | 100,000 | 95.25 | 91.62 | 99.97 | 99.95 | 99.75 | 99.41 |
| Pandemic, $\approx 0$ SNPs | 100,000 | 69.75 | 42.18 | 77.02 | 57.45 | 68.64 | 35.95 |

**Table S7 Comparators on the RNASim and Jukes–Cantor alignments.** Means over five replicate datasets at each size, on the alignments of Table S4. Every method builds its own starting tree. RF error and time of VecME are defined as in Table S4. Times of the other programs are the wall time of the whole program, which includes reading the alignment. VecME and DIPPER: one B200 GPU and 12 CPU threads. FastTree and VeryFastTree: 64 CPU threads, each program with the options given in Methods, with (ML) or without (ME) its maximum-likelihood phase.

| | | | Minimum evolution | | Maximum likelihood | |
|---:|---:|---:|---:|---:|---:|---:|
| Leaves | VecME | DIPPER | FastTree | VeryFastTree | FastTree | VeryFastTree |
| *RNASim, RF error (%)* | | | | | | |
| 1,000 | 18.31 | 20.98 | 18.01 | 18.07 | 14.42 | 14.44 |
| 5,000 | 14.91 | 18.82 | 14.78 | 14.86 | 11.78 | 11.98 |
| 10,000 | 13.67 | 17.78 | 13.64 | 13.63 | 10.75 | 10.79 |
| 50,000 | 9.93 | 19.39 | 9.94 | 9.94 | 7.87 | 7.90 |
| 100,000 | 8.75 | 16.74 | 8.75 | 8.74 | 6.98 | 6.99 |
| *RNASim, time (s)* | | | | | | |
| 1,000 | 0.046 | 1.64 | 9.94 | 7.80 | 16.3 | 9.15 |
| 5,000 | 0.410 | 2.52 | 53.3 | 39.2 | 82.2 | 42.4 |
| 10,000 | 0.856 | 5.01 | 108 | 79.9 | 170 | 84.3 |
| 50,000 | 4.23 | 22.6 | 590 | 410 | 862 | 429 |
| 100,000 | 8.96 | 81.6 | 1,173 | 816 | 1,738 | 843 |
| *JC, RF error (%)* | | | | | | |
| 1,000 | 4.25 | 6.60 | 4.23 | 4.23 | 2.61 | 2.63 |
| 5,000 | 3.36 | 6.01 | 3.37 | 3.37 | 1.93 | 1.84 |
| 10,000 | 3.05 | 6.21 | 3.05 | 3.05 | 1.76 | 1.74 |
| 50,000 | 2.57 | 4.91 | 2.57 | 2.57 | 1.61 | 1.61 |
| 100,000 | 2.42 | 4.40 | 2.42 | 2.42 | 1.61 | 1.60 |
| *JC, time (s)* | | | | | | |
| 1,000 | 0.036 | 1.60 | 52.1 | 40.7 | 75.8 | 45.4 |
| 5,000 | 0.322 | 2.58 | 274 | 198 | 384 | 208 |
| 10,000 | 0.705 | 5.25 | 561 | 393 | 782 | 409 |
| 50,000 | 6.75 | 29.1 | 3,123 | 1,902 | 4,178 | 1,957 |
| 100,000 | 16.0 | 100 | 6,254 | 3,755 | 8,284 | 3,850 |

**Table S8** Recovery from a random starting tree at 10,000 leaves. Values are mean ± sample SD across five replicates. VecME sample and DIPPER construct starting trees de novo. VecME random and the CPU ME/ML methods start from supplied random trees, so these rows assess recovery from a poor starting tree rather than the default CPU inference pipeline, which is in Table S7. ML includes maximum-likelihood refinement. CPU thread counts and GPU counts are taken from the run records, with one GPU for DIPPER. Hardware and timing scopes differ. VecME time excludes alignment loading and diagnostic calculations.

| Data | Method | Time (s) | RF (%) | CPU threads | GPUs |
| --- | --- | ---: | ---: | ---: | ---: |
| RNASim | VecME sample | $0.856 \pm 0.053$ | $13.67 \pm 0.43$ | 12 | 1 |
| RNASim | VecME random | $3.05 \pm 0.14$ | $13.70 \pm 0.46$ | 12 | 1 |
| RNASim | DIPPER | $5.01 \pm 0.05$ | $17.78 \pm 0.43$ | 12 | 1 |
| RNASim | FastTree ME | $155.42 \pm 6.23$ | $64.34 \pm 8.36$ | 64 | 0 |
| RNASim | VeryFastTree ME | $90.56 \pm 3.45$ | $58.97 \pm 7.58$ | 64 | 0 |
| RNASim | FastTree ML | $280.93 \pm 13.15$ | $14.47 \pm 1.49$ | 64 | 0 |
| RNASim | VeryFastTree ML | $103.90 \pm 3.61$ | $14.29 \pm 0.66$ | 64 | 0 |
| JC | VecME sample | $0.705 \pm 0.022$ | $3.05 \pm 0.11$ | 12 | 1 |
| JC | VecME random | $2.80 \pm 0.06$ | $3.04 \pm 0.09$ | 12 | 1 |
| JC | DIPPER | $5.25 \pm 0.02$ | $6.21 \pm 0.12$ | 12 | 1 |
| JC | FastTree ME | $823.06 \pm 13.40$ | $33.51 \pm 14.61$ | 64 | 0 |
| JC | VeryFastTree ME | $475.03 \pm 14.59$ | $33.55 \pm 12.38$ | 64 | 0 |
| JC | FastTree ML | $1{,}230.72 \pm 102.35$ | $2.00 \pm 0.16$ | 64 | 0 |
| JC | VeryFastTree ML | $525.70 \pm 22.44$ | $1.92 \pm 0.07$ | 64 | 0 |

**Table S9** **Error against alignment length.** Jukes–Cantor alignments of $10^4$ sequences simulated on the same true trees with more sites; five replicates each. RF: Robinson–Foulds error of the VecME tree against the true tree, as a mean over the replicates. $\Delta$: relative difference in exact BME length (VecME − true tree)/true tree, both scored on the full distance matrix, as a mean over the replicates; negative when the VecME tree is the shorter. Shorter than truth: replicates in which the VecME tree is shorter than the true tree.

| Sites | RF (%) | $\Delta$ ($\times 10^{-6}$) | Shorter than truth |
| --- | ---: | ---: | ---: |
| $10^4$ | 3.06 | $-105$ | 5/5 |
| $10^5$ | 0.84 | $-10$ | 5/5 |
| $10^6$ | 0.26 | $-1$ | 5/5 |

**Table S10 Random-tree simulations.** Jukes–Cantor alignments of 10,000 sites simulated on pure-birth (Yule) trees with the same birth rate at every size, so that every lineage is independent and none is added by expansion. Means over five replicate datasets, with a single run for DIPPER at $10^6$ and $10^7$ leaves. RF error and time of VecME are defined as in Table S4; its s.d. of RF error is 0.37 points at 1,000 leaves and at most 0.13 above. VecME and DIPPER: one B200 GPU and 12 CPU threads. FastTree and VeryFastTree: 64 CPU threads, each program from its own starting tree with the options given in Methods, with (ML) or without (ME) its maximum-likelihood phase. A dash marks a size that was not run.

| | | | Minimum evolution | | Maximum likelihood | |
|---:|---:|---:|---:|---:|---:|---:|
| Leaves | VecME | DIPPER | FastTree | VeryFastTree | FastTree | VeryFastTree |
| *RF error (%)* | | | | | | |
| 1,000 | 1.75 | 2.65 | 1.77 | 1.77 | 1.24 | 1.22 |
| 5,000 | 1.84 | 3.15 | 1.84 | 1.84 | 1.30 | 1.33 |
| 10,000 | 1.78 | 3.20 | 1.77 | 1.77 | 1.29 | 1.30 |
| 50,000 | 1.81 | 3.02 | 1.80 | 1.80 | 1.30 | 1.30 |
| 100,000 | 1.82 | 3.04 | 1.82 | 1.82 | 1.32 | 1.31 |
| 1,000,000 | 1.82 | 6.43 | – | – | – | – |
| 10,000,000 | 1.81 | 6.36 | – | – | – | – |
| *Time (s)* | | | | | | |
| 1,000 | 0.029 | 1.58 | 42.4 | 33.7 | 60.3 | 36.5 |
| 5,000 | 0.246 | 2.59 | 233 | 171 | 321 | 178 |
| 10,000 | 0.601 | 5.24 | 491 | 345 | 673 | 356 |
| 50,000 | 5.25 | 28.9 | 2,883 | 1,759 | 3,822 | 1,807 |
| 100,000 | 13.7 | 101 | 5,949 | 3,591 | 7,740 | 3,661 |
| 1,000,000 | 174 | 635 | – | – | – | – |
| 10,000,000 | 2,298 | 21,728 | – | – | – | – |

**Table S11 Agreement and support on SARS-CoV-2 genomes, by the substitutions on a branch.** Branches of at least half a substitution in the VecME tree and in the MAPLE tree of the same 2,072,111 genomes. Shared is the percentage of branches whose split is also in the other tree. Exact and transfer support (percent) are means over 100 VecME bootstrap trees, also for the branches of the MAPLE tree. Repeat is the mean share of 8 repeated searches that return the branch.

| | Branches of the VecME tree | | | | | Branches of the MAPLE tree | | | |
|:---|---:|---:|---:|---:|---:|---:|---:|---:|---:|
| Substitutions | Branches | Shared | Exact | Transfer | Repeat | Branches | Shared | Exact | Transfer |
| 1 | 302,931 | 83.5 | 47 | 63 | 87 | 317,249 | 80.8 | 44 | 61 |
| 2 | 79,285 | 96.6 | 73 | 82 | 94 | 86,035 | 94.3 | 71 | 81 |
| 3 | 28,459 | 97.3 | 82 | 89 | 95 | 31,219 | 95.3 | 81 | 89 |
| 4–5 | 16,591 | 97.3 | 87 | 92 | 95 | 18,235 | 96.1 | 87 | 93 |
| $\geq 6$ | 5,474 | 96.1 | 89 | 93 | 94 | 5,857 | 95.2 | 90 | 95 |
| All | 432,740 | 87.5 | 56 | 70 | 89 | 458,595 | 85.1 | 54 | 68 |

**Table S12 Named variants in the tree of 2,072,111 SARS-CoV-2 genomes.** A variant is the set of genomes with its Pango label or that of a descendant lineage. Its branch in a tree is the longest branch among those whose clade differs from that set by the fewest genomes, to within ten. Misplaced genomes are the genomes by which the clade and the set differ, for VecME and for MAPLE. The count for Omicron consists of genomes with recombinant lineage names, which both trees place inside the clade. Differ counts the genomes by which our clade differs from the nearest clade of the MAPLE tree. Substitutions are the estimated length of the branch in each tree. Exact and transfer support come from 100 bootstrap trees, and Repeat is the share of 8 repeated searches that return the identical clade.

| | | Misplaced | | | Substitutions | | VecME support (%) | | |
|---|---:|---:|---:|---:|---:|---:|---:|---:|---:|
| Variant | Genomes | Ours | MAPLE | Differ | Ours | MAPLE | Exact | Transfer | Repeat |
| Delta (B.1.617.2) | 1,071,716 | 11 | 5 | 6 | 5 | 5 | 28 | 100.00 | 25 |
| Omicron (B.1.1.529) | 491,765 | 4,940 | 4,940 | 6 | 21 | 28 | 38 | 100.00 | 25 |
| Alpha (B.1.1.7) | 289,119 | 5 | 0 | 5 | 8 | 7 | 4 | 99.99 | 12 |
| Iota (B.1.526) | 10,364 | 15 | 21 | 0 | 2 | 3 | 17 | 97.18 | 12 |
| Epsilon (B.1.429) | 8,308 | 1 | 1 | 0 | 5 | 5 | 80 | 99.94 | 100 |
| Gamma (P.1) | 6,554 | 0 | 0 | 0 | 13 | 16 | 99 | 100.00 | 100 |
| Beta (B.1.351) | 3,665 | 24 | 22 | 1 | 4 | 6 | 22 | 99.97 | 38 |
| Mu (B.1.621) | 1,754 | 0 | 0 | 0 | 17 | 19 | 100 | 100.00 | 100 |

**Table S13 Sensitivity of local resolution to the transfer bootstrap support threshold.** Counts are monthly medians of the number of contemporaneous genomes in the smallest eligible clade of a genome. The second column counts the months, of the 34 analysed, in which that median is below 100. Branch-length and sampling-date criteria were unchanged.

| | | Median count | |
|---:|---:|---:|---:|
| Support threshold | Months with median $< 100$ | June 2021 | January 2022 |
| 70% | 21 | 1,402 | 42,211 |
| 75% | 18 | 16,378 | 96,450 |
| 80% | 12 | 43,790 | 96,567 |
| 90% | 0 | 47,697 | 96,663 |

**Table S14 Transfer bootstrap support on SILVA Release 144 by split size.** Support from 100 column-bootstrap replicates for all 4,212,926 internal branches of the tree of the 4,212,929 distinct sequences searched (of 9,183,096), by the number of sequences $p$ on the smaller side of the split. Entries are in percent.

| Split size $p$ | Branches | Median TBE | IQR (Q25–Q75) | Mean TBE | TBE $\geq 70\%$ | TBE $\geq 80\%$ |
|---|---:|---:|---:|---:|---:|---:|
| 2 | 1,285,960 | 30.00 | 9.00–58.00 | 36.91 | 17.87 | 14.11 |
| 3-10 | 1,888,247 | 35.17 | 16.60–64.00 | 41.54 | 21.23 | 15.16 |
| 11-100 | 826,957 | 44.47 | 19.75–78.40 | 48.82 | 31.02 | 23.80 |
| 101-1k | 173,640 | 61.04 | 30.75–88.03 | 58.06 | 42.63 | 33.43 |
| 1k-10k | 33,824 | 74.25 | 49.04–92.72 | 68.92 | 55.02 | 42.85 |
| >10k | 4,298 | 87.78 | 69.35–97.08 | 80.89 | 74.01 | 63.19 |

**Table S15 Agreement with genome-based taxonomy.** Trees of the 19,777 unique SILVA Release 144 sequences that carry a Genome Taxonomy Database classification, scored against that classification. Columns give the mean, over taxa with at least five such sequences (80 phyla, 200 classes, 449 orders, 697 families, 593 genera), of the best $F_1$ over every split of the tree; the last column gives the share of branches (per cent) whose clade is a union of whole taxa.

| Tree | Phylum | Class | Order | Family | Genus | Consistent |
| --- | ---: | ---: | ---: | ---: | ---: | ---: |
| VecME, within the full tree | 0.87 | 0.88 | 0.88 | 0.86 | 0.80 | 43 |
| VecME, these sequences alone | 0.87 | 0.88 | 0.88 | 0.86 | 0.80 | 44 |
| FastTree, distance stage only | 0.87 | 0.88 | 0.88 | 0.86 | 0.80 | 44 |
| FastTree, with likelihood | 0.87 | 0.88 | 0.88 | 0.86 | 0.80 | 43 |
